# Antaeus: Experiment-trained protein ensembles surpass and repair their force field

**DOI:** 10.64898/2026.12.21.775753

**Authors:** Siyuan Ma, Sunan Tian, Yanze Li, Qungying Li, Zhikang Chen, Qixin Zhang, Zhiguang Chen, Haowei Wang, Kanglu Zhao, Yun Liu, Xiangfei Han, Tingting Zhu, Yang Liu, Dacheng Tao

## Abstract

Proteins work as ensembles of interconverting structures whose populations shift with temperature, acidity, salt and mutation^1,2^. Deep generative models now draw such ensembles orders of magnitude faster than molecular dynamics^3–5^, but they learn from simulations and therefore inherit the errors of the force field that produced their training data^6,7^. Here we show that a generative model trained to reproduce experimental measurements across thousands of proteins becomes more accurate than the force field that taught it, and can then correct that force field. The model, Antaeus, is pretrained on simulations from a single force field and aligned to nine kinds of experimental data, and temperature, pH, ionic strength, denaturant and pressure act on it only through exact thermodynamic relations. On 13,135 public measurements of held-out proteins, spanning nuclear magnetic resonance, small-angle scattering, crystallography, mutational stability and melting, Antaeus is more accurate than four modern force fields, its teacher included, and two generative models. Written back as force-field corrections, what it learns improves simulations of unseen proteins, and an experimentally anchored loop between model and force field converges within six rounds to a limit set by the force-field functional form. The remaining gap lies in cation– *π*, salt-bridge and aromatic interactions, and adding electronic polarization to only those residues largely closes it.

---

Structure prediction has made the single most probable conformation of a protein almost routine ^8,9^. Function, however, lives in the alternatives: the minor state that binds a drug, the hinge that opens a substrate channel, the partially unfolded form that aggregates, the change in population that a point mutation or a drop in pH brings about ^1,2,10^. Describing a protein therefore means describing a Boltzmann ensemble and how that ensemble responds to its surroundings.

Molecular dynamics has been the reference method for this task for decades ^11,12^. It is expensive, and a new generation of deep generative models now reproduces simulated ensembles thousands of times faster ^3–5,13,14^. Trained on large simulation corpora such as mdCATH ^15^, these emulators have made ensemble prediction practical at the proteome scale. Yet their ground truth is still a simulation. A perfect emulator of a force field is exactly as accurate as that force field, and modern force fields disagree with one another, and with experiment, on quantities as basic as the compactness of disordered chains, the balance of salt bridges and the stability of folded states ^6,7,16–18^. Faster emulation of simulation leaves this ceiling where it is.

Experiments measure the real ensemble. Nuclear magnetic resonance (NMR) chemical shifts, order parameters and couplings, small-angle scattering, hydrogen–deuterium exchange, cryo-electron microscopy and thermal denaturation each report a different projection of it ^19^. These data are abundant in aggregate but individually sparse and indirect. They have been used to reweight or restrain simulations of one protein at a time ^20–23^ or to refit a handful of force-field parameters against small sets of observables ^24,25^. Neither route produces a model that carries what it learned to a protein it has never seen, and neither returns that knowledge to the simulations that the field still relies on.

We asked whether experiment itself can serve as the training target of a transferable ensemble model, and what such a model could give back to physics. Three requirements follow. First, the model must learn a free-energy landscape over conformations, not merely a sampler, so that populations, free-energy differences and rates can be read out and compared with measurements. Second, it must respond to temperature, pH, salt, denaturant and pressure in a physically exact way, because experiments are recorded under widely different conditions and a learned condition embedding offers no guarantee outside its training range. Third, what the model learns must be expressible in the language of force fields, so that its corrections can be tested where force fields are tested, in simulations of proteins that neither model has seen. A loop that feeds such corrections back into simulation and then retrains the model on the improved simulations risks the degeneration seen when generative models are trained on their own outputs ^26,27^, so the loop must be anchored to measurements at every turn.

Here we present Antaeus, named after the giant of Greek myth who was invincible while his feet touched the ground. Its ground is experiment. Antaeus learns from simulations with a single force field, CHARMM22* (ref. 28), and is then aligned to nine experimental modalities; the thermodynamic conditions act on its free energy only through exact identities (Fig. 1). On public measurements of proteins it has never seen, it is more accurate than its teacher, three other modern force fields ^7,29,30^ and two generative models (Fig. 2). It captures the states of conformational landscapes (Fig. 3) and predicts melting, titration, mutational and kinetic behaviour from one free-energy function (Fig. 4). Distilled back into the teacher, it improves simulations of held-out proteins, and an anchored student–teacher loop converges to a measurable limit set by the force-field functional form (Fig. 5). That limit is chemically specific: it identifies missing electronic polarization in cation–*π*, salt-bridge and aromatic interactions, a prediction we test with polarizable force fields against simulation, mutational, quantum-chemical and crystallographic data (Fig. 6).

**Fig. 1.**
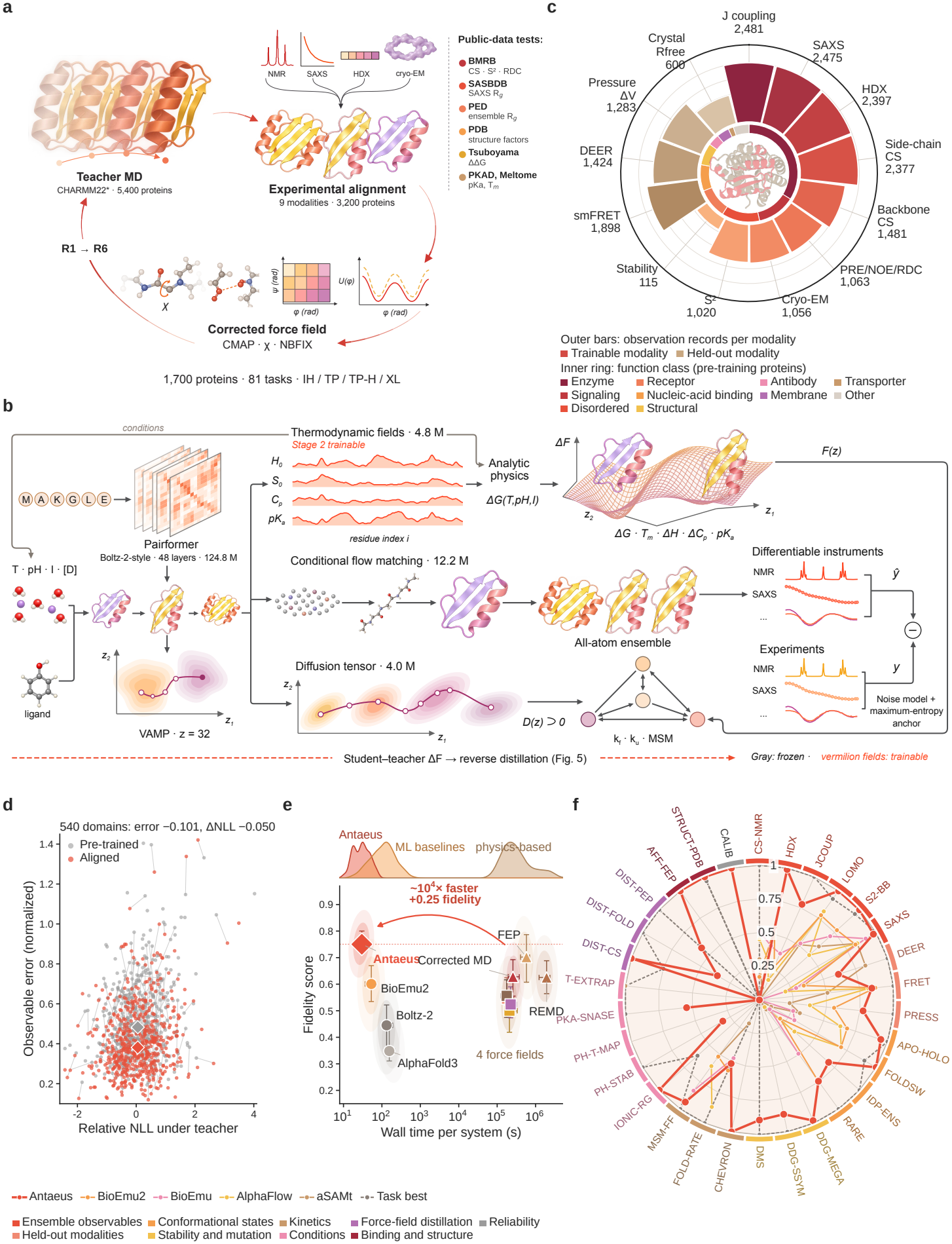
Antaeus learns protein ensembles from experiment and returns what it learns to the force field. **a**, Training and evaluation design. A single teacher force field (CHARMM22*, 5,398 mdCATH domains) supplies pretraining simulations; nine experimental modalities on about 3,200 proteins align the model; public measurements from BMRB, SASBDB, PED, PDB, the mega-scale stability dataset, PKAD and the Meltome atlas test it. Distilled CMAP, *χ* and NBFIX corrections return to the teacher over loop rounds R1–R6. Evaluation covers about 1,700 proteins, 81 tasks and four cohorts. **b**, Architecture. The Pairformer trunk and VAMP encoder map sequence and conformations to 32 latent coordinates; the thermodynamic field head outputs *H*_0_, *S*_0_, *C*_*p*_ and site p*K*_a_ fields that a parameter-free identity layer converts into *F*(*z* | *s*, *c*); a conditional flow-matching decoder produces all-atom ensembles; a diffusion tensor *D (z)* yields rates and Markov state models; differentiable instruments compare predictions with experiments under a noise model and a maximum-entropy anchor. Parameter counts are given for each module. **c**, Experimental records per modality (outer bars; held-out modalities in tan) and functional classes of pretraining proteins (inner ring, ten classes). **d**, Observable error against the relative negative log-likelihood under the teacher for 540 domains before (grey) and after (red) alignment; lines connect the same domain, diamonds mark medians. **e**, Fidelity score against wall time per system for Antaeus, machine-learning baselines and physics-based pipelines (force-field MD, corrected MD, free-energy perturbation, replica exchange). Points, medians; bars, interquartile ranges; top, marginal densities of wall time. **f**, Scaled scores in the IH cohort of the full roster for Antaeus, BioEmu2, BioEmu, AlphaFlow, aSAMt and the best other method of each task (dashed), grouped by capability dimension (outer ring).

**Fig. 2.**
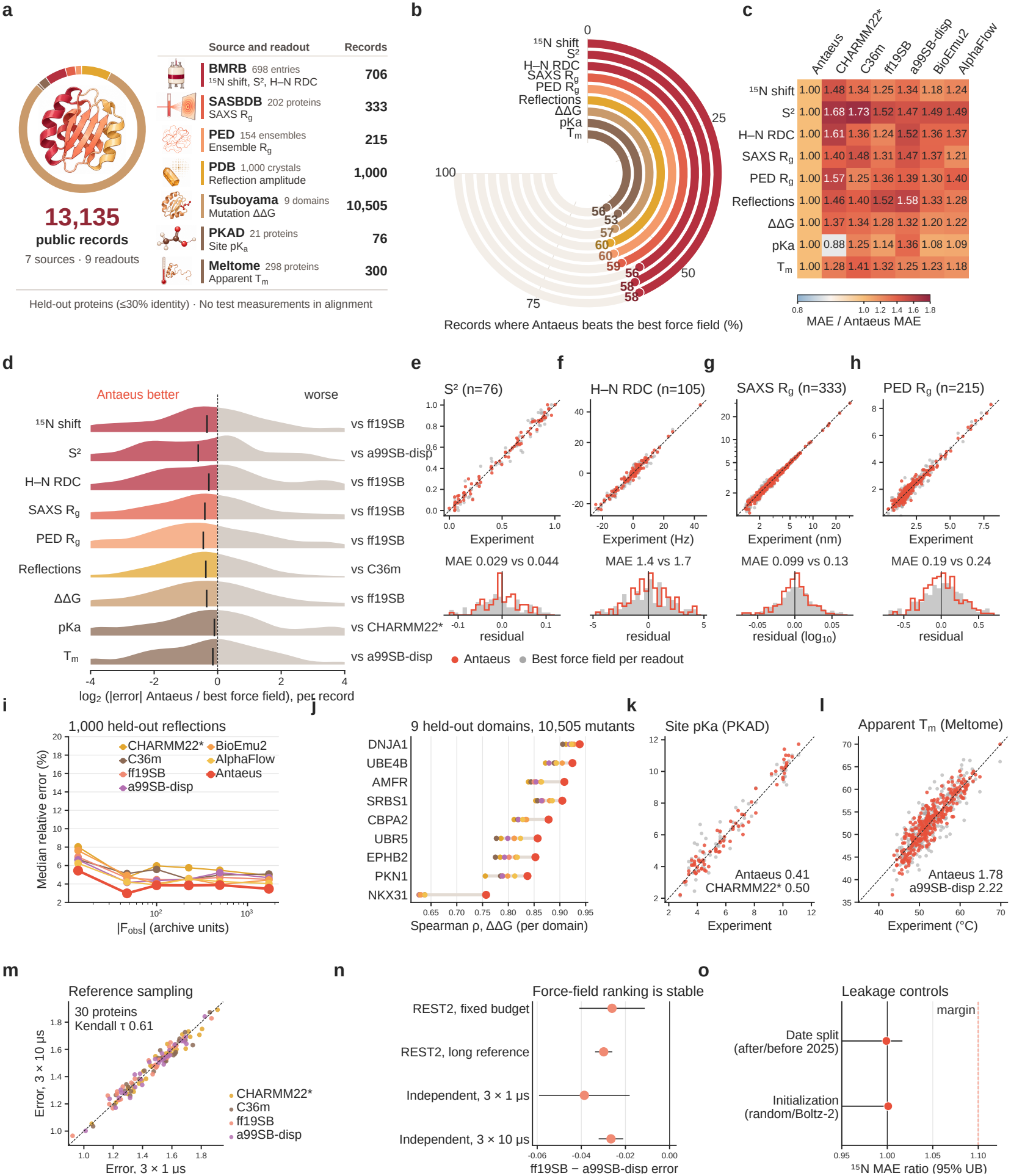
Antaeus is more accurate than its teacher, three other force fields and two generative models on public measurements of held-out proteins. **a**, The seven public sources, with the readouts and numbers of entries, proteins or mutations used. All test proteins share at most 30% sequence identity with the training set, and no test measurement entered alignment. **b**, Percentage of records for which Antaeus has a lower error than the best force field for that readout. **c**, Mean absolute error of each method relative to Antaeus for nine readouts, with each protein weighted equally (values below 1, method more accurate than Antaeus). **d**, Distributions of the per-record log_2_ ratio of the Antaeus error to that of the best force field (named at right); vertical ticks, medians. **e–h**, Predicted against measured backbone *S*^2^ (**e**), H–N RDCs (**f**), SAXS radii of gyration (**g**) and Protein Ensemble Database radii (**h**) for Antaeus (red) and the best force field (grey); below, residual distributions with mean absolute errors. **i**, Median relative error of 1,000 held-out crystallographic amplitudes in six amplitude bins. **j**, Spearman correlation between predicted and measured ΔΔ*G* in each of nine held-out domains (10,505 mutations) for all seven methods. **k**, Predicted against measured site p*K*_a_ values (76 sites in 21 proteins). **l**, Predicted against measured apparent melting temperatures (300 records); numbers, mean absolute errors of Antaeus and the best force field. **m**, Force-field errors from independent sampling of 3× 1 *µ*s against 3× 10 *µ*s for 30 proteins, with the mean Kendall *τ* between the force-field rankings. **n**, Paired difference between the two best force fields (ff19SB minus a99SB-disp) under four sampling schemes (mean and 95% interval). **o**, Leakage controls: ratio of backbone ^15^N errors for sequences released after versus before 1 January 2025 (retrospective grouping) and for random versus Boltz-2 initialization; points, ratios; bars, to the one-sided 95% upper bound; dashed line, non-inferiority margin of 1.10.

**Fig. 3.**
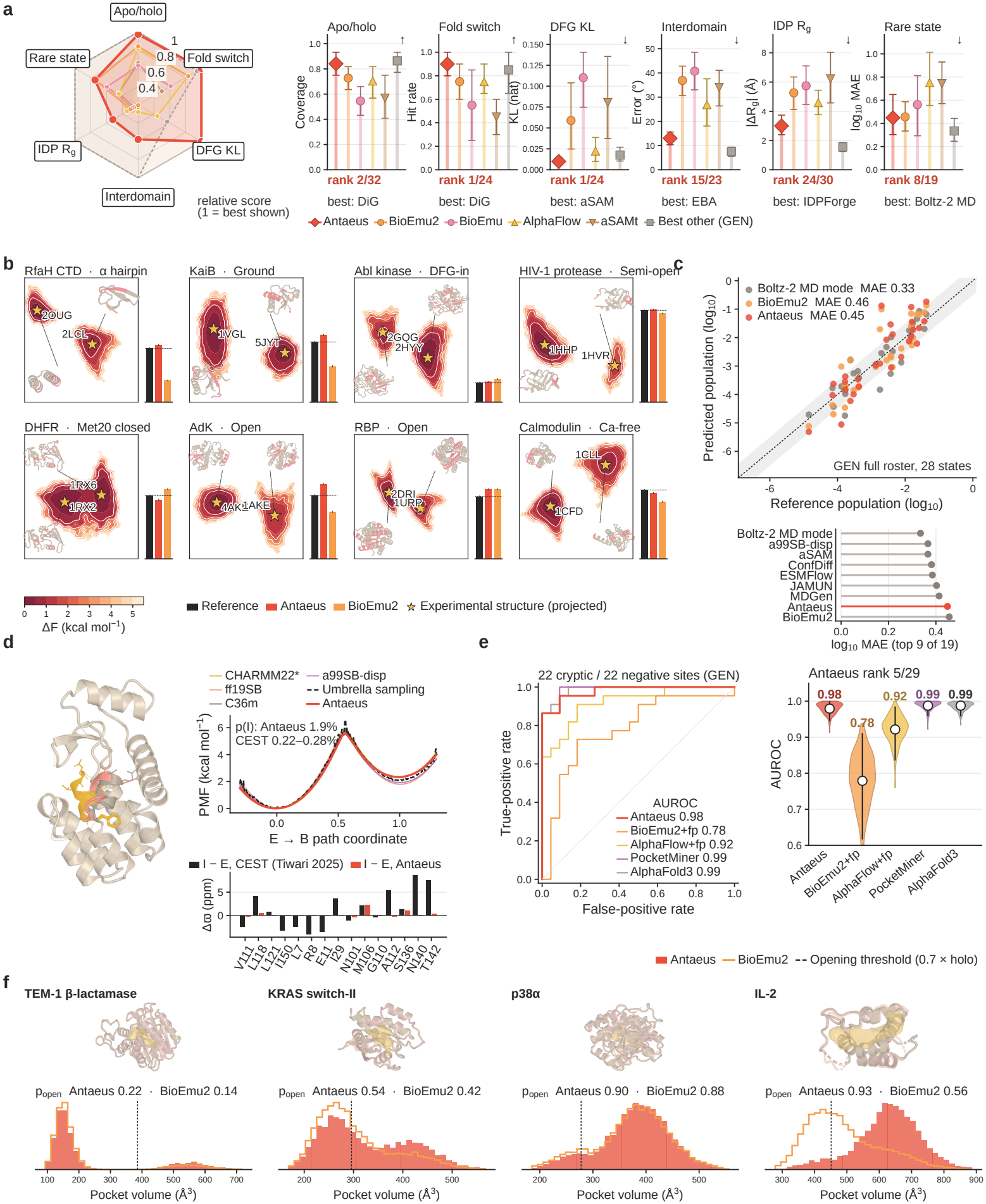
Antaeus captures conformational states, rare-state populations and cryptic pockets. **a**, Six state-level tasks of the full roster (IH cohort). Left, relative scores (1 = best of the methods shown); right, metric values with 95% intervals for Antaeus, four generative baselines and the best other method; below each panel, the rank of Antaeus among all methods and the best method. Arrows indicate the direction of improvement. **b**, Latent free-energy surfaces of eight two-state systems with experimental structures projected (stars, PDB identifiers) and representative structures of each basin. Bars, population of the named state from the reference, Antaeus and BioEmu2. **c**, Predicted against reference populations of 28 rare states for Boltz-2 in molecular-dynamics mode, BioEmu2 and Antaeus (mean absolute log_10_ errors in the key); grey band, ± 0.5 log units. Inset, the nine methods with the lowest error. **d**, T4 lysozyme L99A. Left, structure with the cavity region highlighted; top right, free-energy profile along the E →B path from four force fields, umbrella sampling and Antaeus, with the population of the intermediate I from Antaeus and from CEST ^44^; bottom right, chemical-shift differences between I and E at 15 probes from CEST (black) and Antaeus (red). **e**, Cryptic-pocket detection on 22 cryptic and 22 negative sites. Left, receiver-operating-characteristic curves; right, bootstrap distributions of AUROC (points, means; bars, 95% intervals), with the rank of Antaeus among 29 methods. **f**, Four representative cryptic pockets: structures with the pocket (yellow) and distributions of pocket volume from Antaeus and BioEmu2; dashed line, opening threshold (0.7 of the holo volume); *p*_open_, fraction of samples above the threshold.

**Fig. 4.**
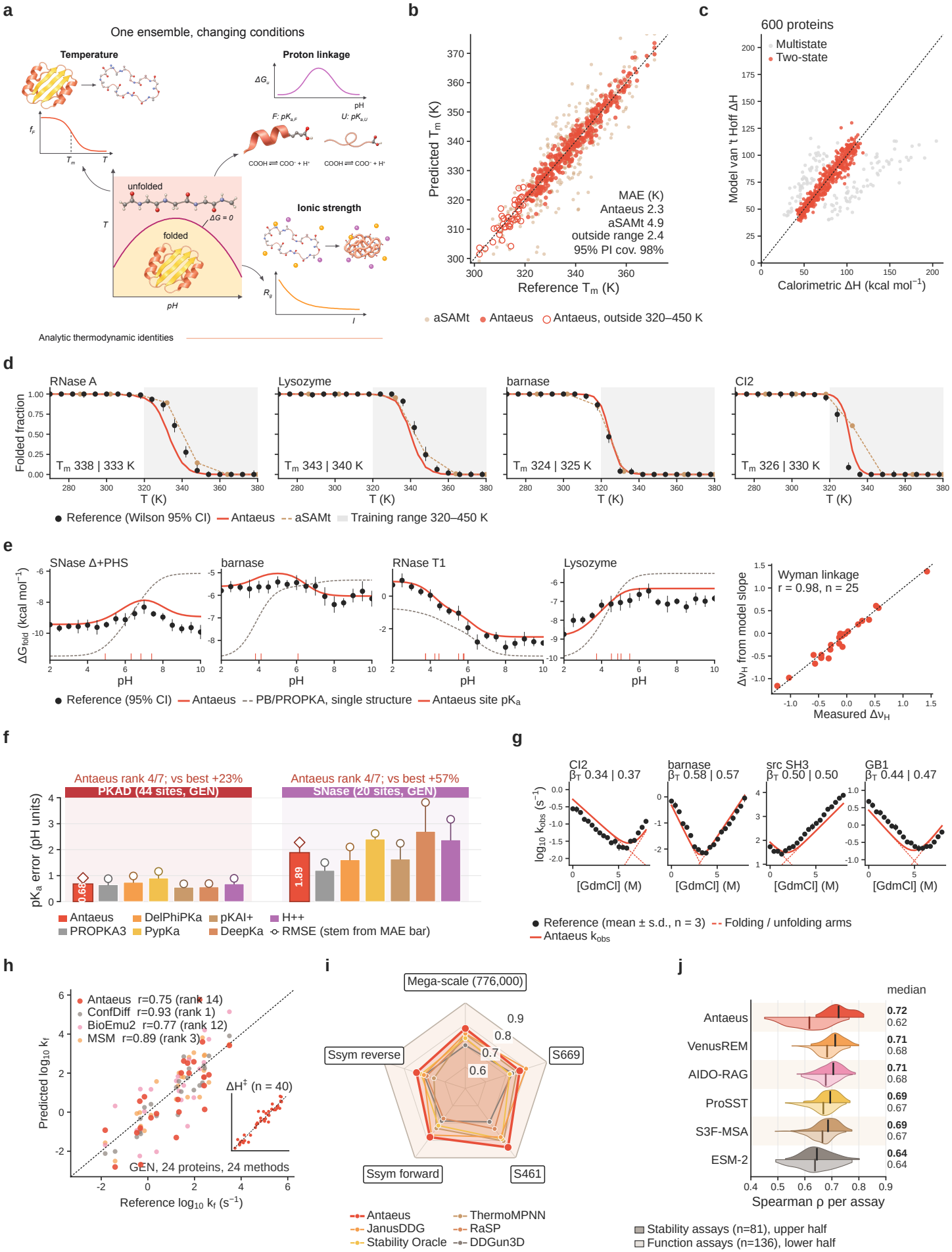
Temperature, pH, mutation and folding kinetics follow from one free-energy function. **a**, Schematic of how one ensemble responds to temperature (melting), protonation (proton linkage between folded and unfolded p*K*_a_ values) and ionic strength (screening of charged chains). **b**, Predicted against reference melting temperatures for 400 proteins (Antaeus, red; aSAMt, tan); open circles, proteins melting outside the 320–450 K pretraining range. **c**, Model van ‘t Hoff enthalpy against calorimetric enthalpy for 600 proteins (two-state, red; multistate, grey). **d**, Melting curves of four proteins; dots, reference with Wilson 95% intervals; grey shading, pretraining temperature range; numbers, reference and Antaeus *T*_m_. **e**, Folding free energy against pH for four proteins: reference (dots, 95% intervals), Antaeus (red) and single-structure Poisson–Boltzmann/PROPKA estimates (dashed); ticks, model site p*K*_a_ values. Right, Wyman linkage: model slope against measured proton uptake for 25 proteins. **f**, p*K*_a_ mean absolute error (bars) and root-mean-square error (stems) of Antaeus and six p*K*_a_ predictors on 44 PKAD sites and 20 buried sites of staphylococcal nuclease Δ+PHS, with the rank of Antaeus. **g**, Chevron plots for four proteins: reference *k*_obs_ (dots, mean ± s.d. of three replicates), Antaeus *k*_obs_ (solid) and its folding and unfolding arms (dashed); Tanford *β*_*T*_, reference and Antaeus. **h**, Predicted against reference folding rates for 24 proteins for Antaeus, ConfDiff, BioEmu2 and Markov state models, with Pearson *r* and ranks among 24 methods; inset, activation enthalpies of 40 proteins. **i**, Pearson correlations of Antaeus and five stability predictors on the mega-scale dataset (776,000 mutations), S669, S461 and the forward and reverse subsets of Ssym. **j**, Per-assay Spearman *ρ* over 217 ProteinGym assays for Antaeus and five protein language or structure models. Upper half of each violin, stability assays (*n* = 81); lower half, function assays (*n* = 136); vertical lines and numbers, medians.

**Fig. 5.**
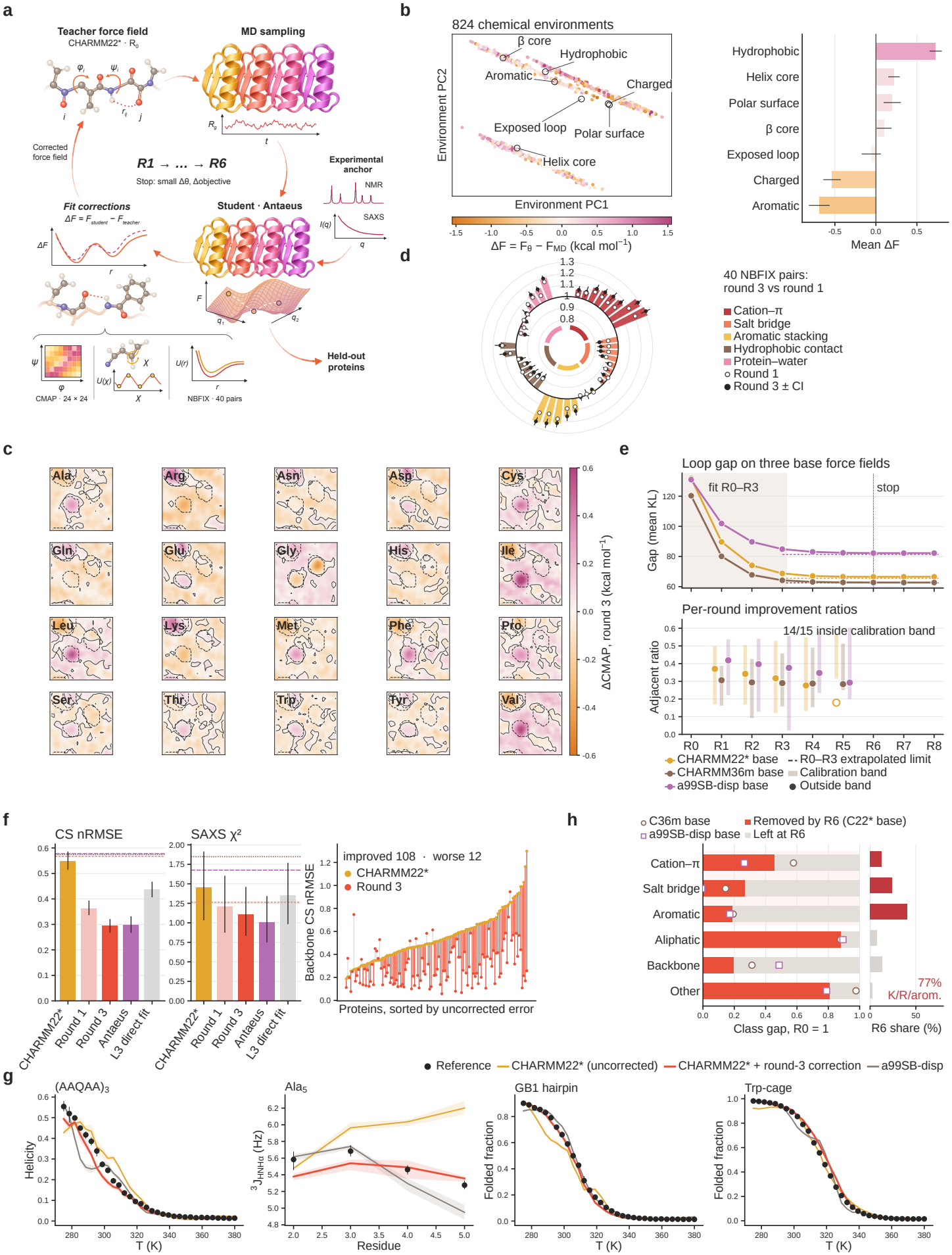
Reverse distillation corrects the teacher force field, and the anchored student–teacher loop converges to a chemically specific limit. **a**, The loop: the teacher force field generates simulations; the experimentally anchored student learns *F*; the difference Δ*F* = *F*_student_ −*F*_teacher_ is fitted as CMAP (24× 24 grid), *χ* torsion and NBFIX (40 pairs) corrections; the corrected force field becomes the next teacher. **b**, Left, Δ*F* = *F*_*θ*_ −*F*_MD_ over 824 chemical environments projected on their first two principal components, with seven environment classes labelled; right, class means with 95% intervals. **c**, Round-3 CMAP corrections for the 20 amino acids; dashed contours, 95% populated regions of the reference set; solid contours, zero level. **d**, Round-3 well-depth scaling of the 40 NBFIX pairs (bars, 95% block-bootstrap intervals) compared with round 1 (open circles), coloured by interaction class. **e**, Top, gap *D*^★^ between the force field and the reference ensembles (mean Kullback–Leibler divergence) over loop rounds R0–R8 for three base force fields; dashed lines, limits extrapolated from rounds R0–R3. Bottom, ratios of successive improvements with their calibration bands; filled markers, inside the band. **f**, Simulations of 120 held-out proteins. Left, backbone chemical-shift error and SAXS *χ*^2^ for CHARMM22*, rounds 1 and 3 of the corrected force field, Antaeus and direct fitting at equal compute (mean ±95% interval); dashed lines, other force fields. Right, per-protein error before (gold) and after (red) the round-3 correction, sorted by uncorrected error. **g**, Peptide and mini-protein benchmarks: helicity of (AAQAA)_3_, ^3^ *J*_HNHα_ couplings of Ala_5_ and folded fractions of the GB1 hairpin and Trp-cage, comparing uncorrected and corrected CHARMM22* with a99SB-disp. **h**, Gap *D*^★^ per interaction class, split into the part removed between rounds R0 and R6 (CHARMM22* base; markers, the other two base force fields) and the part remaining; right, share of the round-6 gap per class.

**Fig. 6.**
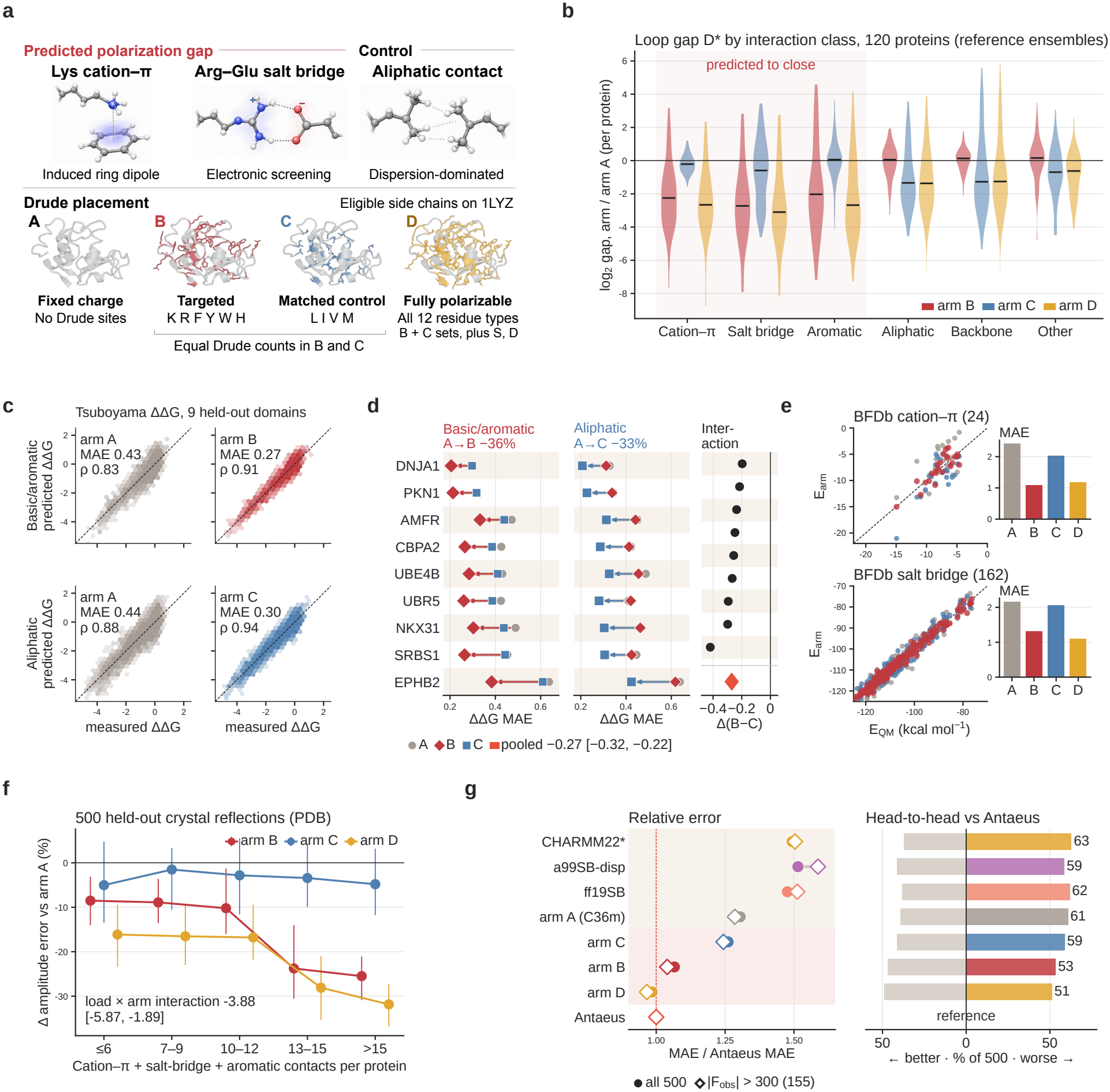
The loop gap identifies missing electronic polarization, confirmed in simulation, mutational stability, quantum chemistry and crystallography. **a**, Four arms built on CHARMM36m: fixed charges (A), Drude oscillators on the residues named by the gap (B; K, R, F, Y, W, H), the same number of Drude sites on aliphatic residues (C; L, I, V, M) and all 12 residue types polarizable (D), shown on the eligible side chains of lysozyme (PDB 1LYZ). **b**, Per-protein change in the reference-ensemble gap relative to arm A by interaction class for arms B, C and D (120 proteins); shading, the three classes predicted to close. **c**, Predicted against measured ΔΔ*G* in nine held-out domains for mutations of basic or aromatic residues (top; arms A and B) and of aliphatic residues (bottom; arms A and C), with mean absolute errors and Spearman *ρ*. **d**, Per-domain mean absolute errors of arms A, B and C for the two residue classes, with the mean reduction from A to the matching arm; right, per-domain interaction (difference in B− C between the classes) and the pooled estimate with 95% interval. **e**, Interaction energies of 24 cation–*π* and 162 salt-bridge dimers from the BioFragment Database against coupled-cluster references for arms A, B and C; insets, mean absolute errors of all four arms. **f**, Change in amplitude error relative to arm A for 500 held-out crystal reflections, binned by the number of cation–*π*, salt-bridge and aromatic contacts per protein (median and interquartile range), with the load-by-arm interaction. **g**, Left, mean absolute amplitude error relative to Antaeus for the four force fields and four arms, over all 500 reflections (filled) and the 155 with |*F*_obs_ |*>* 300 (open); right, percentage of reflections on which each method is better or worse than Antaeus.

## A model grounded in experiment

Antaeus is trained in two movements (Fig. 1a). In the first, it learns the physics of protein motion from 62 ms of simulation of 5,398 CATH domains at five temperatures between 320 and 450 K, all run with one force field, CHARMM22* (refs 15,28). This is the only place in the main model where simulation serves as a training target. In the second, it is aligned to nine experimental modalities on about 3,200 training proteins: backbone and side-chain chemical shifts, NMR order parameters (*S*^2^), paramagnetic relaxation enhancements with nuclear Overhauser effects and residual dipolar couplings (PRE/NOE/RDC), scalar *J* couplings, small-angle X-ray scattering (SAXS), hydrogen–deuterium exchange (HDX), thermal stability and cryo-electron microscopy (cryo-EM) particle images. Four further modalities, double electron–electron resonance (DEER), single-molecule Förster resonance energy transfer (smFRET), high-pressure volume changes (Δ*V*) and crystallographic *R*_free_, never enter training (Fig. 1a,c). Together the corpus holds about 14,500 training-modality records and 5,200 held-out records across ten functional classes (Fig. 1c).

The architecture separates what depends on the environment from what does not (Fig. 1b and Extended Data Fig. 1). A Pairformer trunk initialized from Boltz-2 (ref. 31) reads the sequence. A slow-mode encoder trained with a variational approach for Markov processes (VAMP) ^32^ maps every conformation onto 32 latent coordinates *z* that capture its slowest motions. A thermodynamic head, holding 4.8 million of the model’s 150 million parameters, predicts condition-independent fields over this latent space: a reference enthalpy and entropy, a heat capacity, a microscopic p*K*_a_ for every titratable site, a denaturant *m* value and a volume change. A parameter-free identity layer then combines these fields with the conditions *c* = (*T*, pH, *I*, [D], *P*) through the Gibbs–Helmholtz relation, a binding polynomial with Debye–Hückel screening, linear denaturant extrapolation and a *P*Δ*V* term, yielding a free energy *F*_*θ*_ (*z* | *s, c*) (Methods). Conditions therefore change populations only through exact thermodynamics, and the Maxwell and Wyman linkage relations ^33^ hold by construction. A flow-matching decoder ^34^ turns each latent point into all-atom structures without seeing the conditions, and a position-dependent diffusion tensor turns the same landscape into kinetics through the Smoluchowski equation ^35,36^. Differentiable forward models translate ensembles into each measured quantity during training, while scoring uses forward models from a different family, so that the model cannot profit from the idiosyncrasies of its own predictors (Methods and Extended Data Fig. 3).

Why not simply emulate the teacher more faithfully? Across 540 domains, alignment lowered the observable error by 0.101 normalized units while changing the likelihood of the teacher’s trajectories by only −0.050 (Fig. 1d). Matching the teacher and matching experiment are almost independent directions in model space, and Supplementary Section 2 proves that two ensembles equally close to a reference in Kullback–Leibler divergence can differ without bound in their low-dimensional observables. The route to accuracy runs through the measurements, not through closer imitation of simulation.

Evaluation was designed before the test data were opened (Extended Data Fig. 2) and has three layers. The first is a benchmark of 13,135 public measurements on held-out proteins, scored in the same way for Antaeus, four force fields and two generative models (Fig. 2). The second is a full roster of 81 tasks in nine capability dimensions, on which up to 32 methods from a registered roster of 120 comparators are scored on identical test objects in four cohorts (Fig. 1f and Extended Data Fig. 4). The sequence-isolated cohort (IH) holds proteins below 30% identity to any training sequence, with whole CATH superfamilies and Pfam clans withheld. The test partition (TP), which carries the primary criterion, was fixed by homology partitioning before evaluation, and proteins that fail its homology filter form a separate stratum (TP-H). A cross-laboratory cohort (XL) contains proteins measured independently by at least two laboratories. The third layer scores 13 readouts on 360 proteins of IH, TP and XL against computed reference ensembles, which extends every readout type, including those never used in training, to every protein (Extended Data Fig. 5). Weights, forward models, state definitions, cohort lists, analysis code and random seeds were frozen and their hashes registered before unblinding (Methods).

Across the 186 task–cohort combinations that rank five or more methods, Antaeus is first in 51 and in the top three in 93, with a median rank percentile of 0.19 (Extended Data Fig. 4b–d). Its standing is the same in the held-out cohorts, where it is first in 15, 13, 16 and 7 of the IH, TP, TP-H and XL combinations, and Fig. 1f shows the headline tasks against four generative baselines and the best other method of each task. These results come with a large saving in time: a single forward pass returns the ensemble of a typical protein in tens of seconds, about 10^4^ times faster than free-energy or simulation pipelines that reach a lower fidelity score (Fig. 1e).

### More accurate than its teacher on public measurements

The decisive test compares Antaeus with the force fields on measurements that none of the models has seen. The public benchmark contains 13,135 records on proteins that share at most 30% identity with any training protein and whose measurements were excluded from alignment (Fig. 2a): 706 NMR records from 702 BMRB entries (backbone ^15^N chemical shifts, *S*^2^ and H–N RDCs), 333 SAXS radii of gyration for 202 proteins from SASBDB ^37^, 215 ensemble radii for 154 entries of the Protein Ensemble Database ^38^, 1,000 held-out structure-factor amplitudes from 1,000 PDB entries, 10,505 single-mutation stabilities in nine held-out domains of the mega-scale dataset ^39^, 76 site p*K*_a_ values in 21 proteins from PKAD ^40^ and 300 apparent melting temperatures from the Meltome atlas ^41^. Antaeus, the teacher CHARMM22*, CHARMM36m, Amber ff19SB, a99SB-disp, BioEmu2 and AlphaFlow were scored on identical records with identical forward models.

Antaeus had the lowest mean error on every readout (Fig. 2b–d). Relative to the best force field for each readout, its error was 0.67 times as large for *S*^2^ (0.029 versus 0.044 for a99SB-disp), 0.71 for crystallographic amplitudes (26.2 versus 36.7 archive units for CHARMM36m), 0.77 for SAXS radii (0.099 versus 0.130 nm), 0.78 for mutational ΔΔ*G* (0.33 versus 0.42 kcal mol^−1^), 0.79 for ensemble radii, 0.80 for backbone ^15^N shifts (0.97 versus 1.21 ppm), 0.80 for melting temperatures (1.78 versus 2.22 ^°^C), 0.81 for RDCs and 0.82 for p*K*_a_ values (0.41 versus 0.50 for CHARMM22*). Grouped into six measurement families and weighted by protein, the ratio to the best force field lay between 0.77 and 0.80 for NMR, scattering, ensemble archives, crystallography, mutational stability and condition-dependent thermodynamics, and every family difference from all four force fields and both generative models remained significant after Holm correction. The protein-weighted analysis reverses one ordering: for p*K*_a_ values, CHARMM22* is lower when each of the 21 proteins counts once (0.38 versus 0.43; Fig. 2c), whereas Antaeus is lower per site. The gains are distributed rather than concentrated. Antaeus beat the best force field on 53–61% of individual records for each readout (Fig. 2b), its error distribution is shifted as a whole rather than trimmed at the tail (Fig. 2d), and it tracks *S*^2^, RDC and the two kinds of radius across their full ranges with residuals centred on zero (Fig. 2e–h). For crystallographic amplitudes, its relative error is the lowest in every amplitude bin (Fig. 2i). For mutational stability, it has the highest per-domain Spearman correlation in each of the nine held-out domains (Fig. 2j), and its apparent p*K*_a_ values and melting temperatures follow measurement over their full ranges (Fig. 2k,l).

These comparisons rest on converged reference simulations. Replica exchange with solute tempering ^42^ (four ladders of eight replicas, 1 *µ*s per replica) on 37 proteins and independent sampling of 3 × 1 and 3 × 10 *µ*s on 30 proteins gave the same errors and the same ranking of force fields, with a mean Kendall *τ* of 0.62 and 0.61 between schemes and Amber ff19SB best and a99SB-disp second in every case (Fig. 2m,n). Two controls bound the role of leakage (Fig. 2o). Grouping the BMRB records retrospectively by release date, the 151 sequences first released after 1 January 2025 had a mean error 0.96 times that of 525 earlier sequences (95% interval 0.83–1.11; one-sided upper bound 1.09, inside a preset non-inferiority margin of 1.10). Retraining from a random initialization instead of Boltz-2 weights, with the same budget, changed the error by a factor of 1.01 (0.99–1.05).

Computed reference ensembles extend the comparison to readouts that public data cover only sparsely. On 360 proteins of IH, TP and XL, we forward-modelled 13 readouts, among them DEER distances, smFRET efficiencies, HDX, cryo-EM class populations, crystal amplitudes, pressure volumes and local folding free energies, from reference ensembles of each protein (Extended Data Fig. 5 and Methods). Antaeus had 0.34– 0.46 times the error of the best force field on every readout, ranked first in all 39 readout–cohort combinations and in all 5,000 bootstrap resamples, and had the lower error on 88–96% of individual proteins for the readouts resolved per protein in Extended Data Fig. 5c (Extended Data Fig. 5a–c). The ratio did not rise in the held-out cohorts (per-protein medians 0.44, 0.47 and 0.38 in IH, TP and XL; Extended Data Fig. 5e), and on 1,400 ATLAS proteins the predicted occupancies of six conformational components per protein correlated with the reference at *r* = 0.89, against 0.61 for ff19SB and 0.54 for CHARMM22* (Extended Data Fig. 5d).

The full roster places these results among all available methods (Extended Data Fig. 4a). On ensemble readouts in IH, Antaeus is first among 25–30 methods for backbone and side-chain order parameters, SANS and circular dichroism, and in the top three for SAXS, NOE, PRE and HDX. Other methods lead on two readouts: on backbone chemical shifts, ensembles reweighted with each test protein’s own data lead in every cohort (Antaeus ranks 25th of 25 in IH and 8th in TP), and on RDC *Q* factors a generative ensemble leads (Antaeus, 20th of 25).

Three controls locate the source of the gains. First, the student surpasses whichever force field teaches it. Trained on the same 1,400 ATLAS proteins ^43^ with CHARMM22*, CHARMM36m or a99SB-disp as teacher, the student’s error was 0.43, 0.45 and 0.45 times that of its own teacher, below the teacher for 97–98% of proteins in each case, and the three ratios differed by at most 2.3 percentage points (Extended Data Fig. 6a). Second, when inference-time guidance, Bayesian–maximum-entropy reweighting ^23^ and metainference ^22^ were given the experimental data of each test protein, all three remained less accurate than Antaeus without those data; only Antaeus given the same information improved further (Extended Data Fig. 7). Third, scoring with a forward-model family different from the training family shrank the margin over the teacher but preserved it in every combination, and injecting up to ten times the nominal measurement noise kept the error ratio at or below 0.90 (Extended Data Fig. 3b,d). Removing any one modality from training raised the error on that modality but left it below the teacher, and adding modalities improved fidelity almost monotonically (Supplementary Fig. 38).

### Conformational states and hidden pockets

Accurate averages can hide wrong distributions. We therefore asked whether Antaeus captures the shape of a landscape: which states exist, how populated they are and where they open (Fig. 3a). It recovered both folds of 90% of fold-switching proteins, first among 24 methods, and reproduced the distribution of kinase DFG states with a divergence of 0.010 nat, first among 24 (next best, 0.018). It covered both apo and holo structures in 84% of proteins, second among 32 methods behind DiG (86%). Three state-level tasks are led by specialized methods: interdomain angles (Antaeus 13.0°, 15th of 23; best 7.5°), radii of disordered proteins (3.0 Å, 24th of 30; best 1.6 Å, from a disorder-specific generator) and rare-state populations (log_10_ error 0.45, 8th of 19; best 0.33, Boltz-2 in molecular-dynamics mode).

Eight two-state systems show how states are represented (Fig. 3b). In each, the experimental structures of both states project onto separate basins of the Antaeus latent free-energy surface, and the predicted populations track the references. The cases include the *α*-hairpin to *β*-barrel switch of the RfaH C-terminal domain ^45^, the ground and fold-switched states of KaiB ^46^, the closed Met20 loop of dihydrofolate reductase and the open states of adenylate kinase and ribose-binding protein. BioEmu2 assigns too little population to one of the two states in several of these systems, most visibly in RfaH, KaiB and adenylate kinase (Fig. 3b; all 24 systems in Supplementary Fig. 7). For 28 rare states measured by relaxation dispersion, predicted populations followed the references over four orders of magnitude, with a log_10_ error of 0.45, equal to BioEmu2 (0.46) and above Boltz-2 in molecular-dynamics mode (0.33) (Fig. 3c).

T4 lysozyme L99A provides the most demanding test ^47,48^. Its ground state E and its minor state B interconvert on the millisecond timescale. The Antaeus free-energy profile along the E-to-B path coincides with an umbrella-sampling reference, including the barrier of about 6 kcal mol^−1^ (Fig. 3d). Antaeus places 1.54% of the population in B, against 1.46–1.50% from chemical exchange saturation transfer (CEST) at the same temperature and pH ^44^, and, without being told that a third state might exist, it places a further 1.89% in a distinct intermediate I (Extended Data Fig. 8b,c). A recent CEST study resolved such an intermediate at 0.22–0.28% ^44^. Antaeus therefore identifies the third state and its structural signature but overestimates its population about sevenfold. Its predicted chemical-shift differences have the measured sign at 13 of 15 probes for B and 10 of 15 for I (Fig. 3d and Extended Data Fig. 8d).

Cryptic pockets, which are closed in the apo structure but open transiently, are the practical payoff of a correct landscape. On 22 cryptic and 22 negative sites, Antaeus reached an area under the receiver-operating-characteristic curve (AUROC) of 0.98, close to the dedicated classifier PocketMiner ^49^ and AlphaFold3 (0.99) and above AlphaFlow and BioEmu2 combined with pocket detection (0.92 and 0.78) (Fig. 3e). Unlike a classifier, Antaeus also reports how often and how widely each pocket opens. In TEM-1 *β*-lactamase, KRAS switch II, p38*α* and interleukin-2, its opening probabilities exceed those of BioEmu2 in every case, most strongly for interleukin-2 (0.93 versus 0.56), and the volume distributions resolve the closed and open populations separately (Fig. 3f; a registry of 1,100 sites in Supplementary Fig. 8).

### Heat, acid, mutation and folding speed from one function

An ensemble model that is right under one condition is of limited use if it fails when the temperature, pH or salt concentration changes. In Antaeus, these variables act only through the identity layer (Fig. 4a), so its transfer across conditions is a direct test of whether the learned fields are physical.

Temperature comes first. Across 400 proteins, Antaeus predicted melting temperatures with a mean absolute error of 2.3 K, against 4.9 K for aSAMt, whose temperature dependence is a learned embedding ^13^ (Fig. 4b). For proteins melting outside the 320–450 K pretraining range, the error was 2.4 K, and the 95% prediction intervals covered 98% of measurements. A sharper test concerns the shape of the transition. The van ‘t Hoff enthalpy of the predicted curves matches calorimetric enthalpies for two-state proteins across 600 proteins but falls below them for multistate proteins (Fig. 4c), reproducing the classical diagnostic for intermediates ^50^ rather than forcing every protein onto a two-state curve, and full melting curves follow the experimental transitions in width as well as midpoint (Fig. 4d and Supplementary Figs 9 and 10).

The pH dependence of stability is where the coupling between conformation and protonation pays off (Fig. 4e). Single-structure electrostatics misplace or invert the stability–pH curves of staphylococcal nuclease, barnase, ribonuclease T1 and lysozyme, whereas Antaeus follows them, with a mean error of 0.36 kcal mol^−1^ over 60 pH scans; on the stricter roster task, which scores a protein-level error over every pH point of 44 proteins, pipelines built on dedicated p*K*_a_ predictors lead and Antaeus ranks sixth of seven (Supplementary Fig. 11). The slope of each curve, which by Wyman linkage equals the difference in bound protons between folded and unfolded states, correlated with measured proton uptake at *r* = 0.98 across 25 proteins (Fig. 4e and Supplementary Fig. 12). The site p*K*_a_ values that drive these curves place Antaeus fourth among seven methods, the other six of which are dedicated p*K*_a_ predictors, both on 44 PKAD sites (0.68, against 0.55– 0.91) and on 20 buried sites of staphylococcal nuclease Δ+PHS ^51^ (1.89, against 1.20–2.70) (Fig. 4f). For the acid-activated chaperone HdeA ^52^, the binding polynomial resolves the unfolding transition into contributions from eight titratable carboxylates and identifies the strongly coupled sites that drive it (Extended Data Fig. 10j). Ionic strength probes electrostatics without protonation changes: Antaeus reproduced salt-induced compaction and expansion of disordered proteins, ranking first among 13 methods on the ionic-strength roster task, and its polymer scaling exponents correlated with experiment at *r* = 0.94 across 90 disordered proteins (Supplementary Fig. 39 and Extended Data Fig. 4b). Combining temperature and pH yields stability phase diagrams in which measured folded and unfolded points fall on the correct side of the predicted Δ*G* = 0 boundary (Supplementary Fig. 39d). Because conditions act through exact identities, the extrapolation error obeys an explicit bound set by the errors of the learned fields (Theorem 1, Methods and Supplementary Section 4), and all 3,920 extrapolation test points fell below it. Replacing the identity layer with a learned condition embedding tripled the free-energy error, and shuffling the condition labels during training removed almost all transfer (Extended Data Figs 10a,b and 6d).

If the free-energy function is right, a mutation is simply a second forward pass. On the mega-scale stability dataset ^39^ (776,000 single mutations), Antaeus reached a Pearson correlation of 0.78, above ThermoMPNN ^53^ (0.75), JanusDDG (0.76) and three other stability predictors (Fig. 4i). It was also highest on S461 (0.84) and on the forward subset of Ssym, and second on S669 (ref. 54; 0.77 versus 0.80 for JanusDDG). Because ΔΔ*G* is the difference of two free energies, forward and reverse predictions are antisymmetric by construction, and Antaeus kept a correlation of 0.74 on reverse mutations, where predictors trained on forward mutations lose accuracy. For the 81 ProteinGym assays that read out stability ^55^, its median Spearman correlation was 0.72, the highest of 14 methods; assays that read out binding, catalysis or growth (136 assays, median 0.62) also depend on partners and substrates outside the single-chain landscape (Fig. 4j and Supplementary Fig. 15). Site-saturation landscapes of GB1, PDZ3, Grb2 SH3 and ubiquitin were reproduced with per-assay correlations of 0.71–0.75 (Supplementary Fig. 40b).

Kinetics come from the same landscape through the diffusion tensor (Methods). Because the *m* value varies with conformation, denaturant shifts both the stability and the position of the transition state, and Antaeus reproduced chevron plots of eight proteins with Tanford *β*_*T*_ values within 0.06 of experiment in seven of them ^56^ (Fig. 4g and Supplementary Fig. 40c). Across 24 proteins of the roster folding-rate task, predicted and measured rates correlated at *r* = 0.75; Markov state models built from simulation (0.89) and ConfDiff (0.93) were more accurate on this task (Fig. 4h). Activation enthalpies of 40 proteins followed the measured values, because the temperature dependence enters through solvent viscosity and the Gibbs–Helmholtz fields (Fig. 4h, inset). For 12 fast-folding proteins ^12,57^ never used in training, the latent kinetics passed Chapman–Kolmogorov tests, committor probabilities matched references from long trajectories, and the three slowest implied timescales agreed with trajectory-based Markov models ^58^ (Supplementary Figs 24 and 40d). The PDZ3 domain shows how the landscape transmits a perturbation ^59,60^: across 30 double-mutant cycles, predicted and measured coupling energies correlated at *r* = 0.91 (Supplementary Fig. 40e).

### Teaching the teacher

Antaeus is more accurate than its teacher. Can the teacher learn from it? The difference between the student’s free energy and the teacher’s, Δ*F* = *F*_*θ*_ − *F*_MD_, is a map of where the force field is wrong (Fig. 5a). Resolved over 824 chemical environments, it is systematic rather than random (Fig. 5b). Hydrophobic environments carry positive Δ*F*, meaning that the teacher overstabilizes them, whereas aromatic and charged environments carry negative Δ*F*. Both patterns echo long-standing concerns about the balance of protein–protein and protein–water interactions ^16,17^.

We distilled this map into three families of corrections that molecular dynamics engines accept directly: residue-specific backbone CMAP grids, side-chain *χ*_1_/*χ*_2_ torsion terms and 40 pair-specific Lennard–Jones (NBFIX) corrections ^61^ in five interaction classes (Methods). The CMAP corrections are smooth, residue-specific and confined to populated regions of the Ramachandran plane (Fig. 5c and Supplementary Fig. 25). The NBFIX corrections have chemically interpretable signs (Fig. 5d and Supplementary Fig. 27). All eight cation–*π* pairs are strengthened, by factors of 1.07–1.31, and all eight salt-bridge pairs are weakened, by factors of 0.84–0.97. Independent studies have reported both directions for CHARMM-family force fields ^18,62^, but the model was given no information about them.

The corrected force field was then tested where force fields are tested, in new simulations of 120 held-out proteins that neither model had seen. With round-3 corrections, the backbone chemical-shift error of CHARMM22* fell from 0.55 to 0.30, equal to Antaeus itself, and the SAXS *χ*^2^ fell from 1.46 to 1.11 (Fig. 5f). The chemical-shift error fell in 108 of the 120 proteins and the SAXS error in 73. Fitting the same parameters directly to the experimental data with equal compute reached only 0.44, and distilling from the model before alignment, or applying random corrections of the same magnitude, left the error unchanged (Extended Data Fig. 9d). The improvement therefore comes from what alignment learned. CMAP, torsion and NBFIX terms contributed about 40%, 21% and 39% of it (Extended Data Fig. 9a,b). On classic peptide benchmarks, the corrected force field followed the helicity of (AAQAA)_3_ about as closely as the uncorrected one ^63^, removed the drift of CHARMM22* in the ^3^ *J*_HNHα_ couplings of Ala_5_ ^64^, and tracked the melting of the GB1 hairpin and of Trp-cage (Fig. 5g). It gave the chignolin hairpin population, the *α*-synuclein radius distribution and the PRE and order-parameter profiles of prothymosin *α* and ubiquitin at least as accurately as a99SB-disp (Extended Data Fig. 9k and Supplementary Figs 16 and 17).

The corrected force field can serve as a new teacher. We alternated distillation and retraining, with the same experimental anchor in every round and the student always restarted from pretrained weights, so that improvement could come only from the better teacher (Methods). Theory predicts what should happen. Alignment and distillation are alternating information projections ^65^ onto the set of ensembles consistent with experiment and onto the exponential family of corrected force fields. Each round must therefore lower a joint objective, and near the fixed point the error contracts geometrically at a rate fixed by the canonical correlations between force-field features and observables (Theorem 3, Methods and Supplementary Section 15), much as the expectation–maximization algorithm converges at a rate set by the fraction of missing information ^66^. We ran the loop on three base force fields and followed the gap *D*^★^ between each force field and the reference ensembles for eight rounds (Fig. 5e). The gap fell by 50%, 48% and 37% for CHARMM22*, CHARMM36m and a99SB-disp and stopped changing by round 6. Geometric fits to rounds 0–3 alone, with contraction rates of 0.36, 0.30 and 0.41, extrapolated limits within 1.6% of the values reached at round 6, and the round-to-round improvement ratios fell inside the calibration band in 14 of 15 cases; the exception, CHARMM22* between rounds 5 and 6, converged faster than the band. Over the first three rounds, the student’s test error also followed the trajectory registered after round 1 (Supplementary Section 15). Without the experimental anchor, the student’s error rose in every round and the force-field parameters drifted as a random walk whose squared displacement grew linearly with the number of rounds (Extended Data Fig. 9h), the degeneration expected of a self-consuming loop ^26,27^; a random teacher of the same magnitude left the student unchanged, and direct fitting at equal compute was worse at every budget (Extended Data Fig. 9g).

What the loop cannot remove is as instructive as what it removes. The converged gap *D*^★^ is the divergence that no parameter setting within the current functional form can close (Theorem 3), and it is chemically concentrated (Fig. 5h). On the CHARMM22* base, six rounds removed 88% of the gap in aliphatic contacts and 81% in the remaining contact types, but only 45%, 27% and 19% of the gap in cation–*π*, salt-bridge and aromatic contacts, which together hold 77% of what remains. The other two base force fields show the same pattern, deleting interaction classes from the correction set confirms that cation–*π* and salt-bridge terms carry the largest shares of *D*^★^ (Extended Data Fig. 9j), and the final residual of each protein tracks its *D*^★^ (Spearman 0.81 in IH and 0.88 in TP; Extended Data Fig. 9i). These are the interactions in which the electron density of one partner responds most strongly to the charge of the other, a response that fixed-charge, pairwise-additive electrostatics cannot represent. The gap therefore makes a specific prediction: adding electronic polarization to the residues that form these interactions, and to no others, should close it.

### The gap reveals missing polarization

We tested this prediction with four versions of the same base force field, CHARMM36m, run through the same loop with the same 120 proteins and compute (Fig. 6a). Arm A keeps fixed charges. Arm B adds Drude oscillators ^67,68^ to the side chains named by the gap: lysine, arginine and the aromatic residues phenylalanine, tyrosine, tryptophan and histidine. Arm C, the matched control, adds the same number of Drude sites to leucine, isoleucine, valine and methionine, and arm D makes all 12 residue types polarizable.

On the reference ensembles, arm B closed 83% (95% interval 78–87%) of the gap in the three predicted interaction classes but only 9% (0–19%) in the others, whereas arm C closed 4% (−4 to 13%) in the predicted classes and 56% in the others (Fig. 6b). Arm B improved 110 of the 120 proteins, and the same contrast held on 60 validation proteins (85% for B, −6% for C). Arm D closed 91% and 60%.

Public measurements reproduce this double dissociation. In the nine held-out domains of the mega-scale dataset (10,505 single mutations; excluded from training, model selection and arm optimization), arm B lowered the error for mutations of basic and aromatic residues from 0.43 to 0.27 kcal mol^−1^ and raised the Spearman correlation from 0.83 to 0.91, whereas arm C did the same for mutations of aliphatic residues (0.44 to 0.30 kcal mol^−1^; 0.88 to 0.94) (Fig. 6c). Each arm improved its own residue class in all nine domains, by 36% and 33% on average, and the interaction between arm and residue class was −0.27 kcal mol^−1^ (−0.32 to −0.22; Holm *P* = 1.1 × 10^−5^; Fig. 6d). Quantum chemistry agrees. Against coupled-cluster interaction energies of 24 cation–*π* and 162 salt-bridge dimers from the BioFragment Database ^69^, arm B lowered the mean absolute error from 2.41 to 1.08 and from 2.16 to 1.32 kcal mol^−1^, arm D to 1.18 and 1.10, and arm C only to 2.02 and 2.06 (Fig. 6e).

Held-out crystal reflections provide a dose–response test. Across 500 reflections from structures in the PDB, the amplitude error of arms B and D fell more steeply the more cation–*π*, salt-bridge and aromatic contacts a protein contains (median change from arm A in the most loaded proteins, −26% and −32%, against −9% and −16% in the least loaded), whereas arm C stayed within −5% at every load (Fig. 6f). The interaction between load and arm was −3.88 (−5.87 to −1.89; Holm *P* = 7.8 × 10^−5^). On these reflections, the fixed-charge force fields have 1.30–1.51 times the error of Antaeus, arm B 1.07 times and arm D 0.99 times (Fig. 6g). Polarization in the residues identified by the gap thus brings a physics-based force field to the accuracy that Antaeus learned from experiment.

## Discussion

The central result of this work is that the ceiling over ensemble generation was the training target, not the architecture. A model that learns physics from one force field and is then aligned to measurements becomes more accurate than that force field, and than three others, on public measurements of proteins it has never seen, whichever of three force fields serves as its teacher. Two design choices make this possible. Learning a free-energy landscape over slow coordinates, rather than a sampler, lets thousands of sparse and heterogeneous measurements constrain a single object. Routing every thermodynamic condition through exact identities turns transfer across temperature, pH, salt, denaturant and pressure into a property guaranteed by construction and bounded in error, rather than an interpolation learned from data. The same function then yields populations, melting curves, titration curves, mutational effects and folding rates, so these predictions are mutually consistent and must stand or fall together.

The second result reverses the usual relation between machine learning and simulation. Emulators have so far inherited the accuracy of their force fields; here the force field inherits accuracy from the model. Because the corrections are written in the native terms of molecular mechanics (backbone CMAP grids, torsions and pair-specific Lennard–Jones parameters), they can be loaded into existing engines and tested on new simulations, and they improved 108 of 120 held-out proteins. Their signs agree with independent evidence about salt bridges and cation–*π* interactions that the model was never given. The anchored student–teacher loop shows that this exchange can be iterated without the collapse that afflicts generative models trained on their own outputs, and its limit can be predicted from the first rounds.

The third result turns that limit into physics. Within the fixed-charge functional form, the loop converges to a gap *D*^★^ that is concentrated in cation–*π*, salt-bridge and aromatic contacts. Adding Drude polarization only to the residues that form these contacts closed most of the gap, whereas the same number of polarizable sites on aliphatic residues did not, and the same double dissociation appeared in mutational stabilities, quantum-chemical interaction energies and crystal reflections. A machine-learning model trained on experiment has thus pointed to a specific missing term in molecular mechanics and to the residues where it matters most, and a physics-based force field that adds this term approaches the accuracy of the model on held-out crystallographic data. Polarizable force fields have long been expected to help proteins ^67,68^; the loop gap tells developers where to spend their cost, protein by protein and interaction by interaction.

The comparison with the full method roster also shows where specialized tools lead. Experiment-informed reweighting of each test protein’s own data reaches lower backbone chemical-shift errors, disorder-specific generators better radii of disordered chains, simulation-trained Markov and generative models higher correlations with folding rates, and dedicated p*K*_a_ predictors lower site errors (Extended Data Fig. 4 and Fig. 4f,h). For T4 lysozyme L99A, Antaeus places the excited state at its measured population and identifies the intermediate seen by CEST, but assigns it about seven times its measured population. These are the measurements against which the next model should be aligned. The present model is defined for soluble proteins in the absence of ligands, the setting in which the claim of surpassing the teacher is made; membrane proteins, whose environment is absent from the training corpus, are the next domain to add (Extended Data Fig. 10i). Across 26 external benchmarks, Antaeus ranks first on 11 of 42 metrics and in the top three on 20 (Supplementary Fig. 31).

The model also reports when to trust it. Its free-energy prediction intervals are calibrated, with an expected calibration error of 0.007, and a risk score identifies out-of-distribution inputs, from unseen fold classes to de novo designs, with AUROC 0.87–0.91 (Extended Data Fig. 10c–e). Its identifiability bound tells an experimenter how much a planned measurement could narrow the ensemble (Extended Data Fig. 10f), and a simple coverage heuristic selects informative measurements faster than the bound-guided strategy (Extended Data Fig. 10g), so the design of optimal experiments is an open use of the bound. Because each additional condition adds almost no cost once a protein has been processed, Antaeus becomes cheaper than umbrella sampling beyond 20–50 conditions and about tenfold cheaper at 250 (Extended Data Fig. 10h).

Antaeus stays strong by keeping its feet on experimental ground. As public measurements accumulate, each new dataset can sharpen both the model and the force field it teaches, and the functional-form gap measures how much better simulation can become, and which physics it needs, to close the remaining distance.

## Methods

### Notation and overview

A protein is a sequence *s* of length *L* under conditions *c* = (*T*, pH, *I*, [D], *P*): temperature (K), pH, ionic strength (M), denaturant concentration (M) and pressure (bar). Antaeus represents the conditional ensemble as

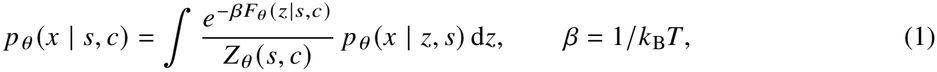

where *z* ∈ ℝ^32^ are slow latent coordinates, *F*_*θ*_ is a free energy over them and *p* _*θ*_ (*x* | *z, s*) decodes all-atom coordinates *x*. Conditions enter only *F*_*θ*_, never the decoder. This separation is the source of the thermodynamic guarantees below. The model has 150 million trainable parameters in five modules (Extended Data Fig. 1a): the trunk (124.8 M), the slow-mode encoder (4.2 M), the thermodynamic field head (4.8 M, 3.2% of the total), the decoder (12.2 M) and the diffusion-tensor head (4.0 M). The identity layer, the forward models used for scoring and the distillation step have no trainable parameters.

### Pretraining data

The only simulation data used to train the main model are the mdCATH trajectories ^15^: 5,398 CATH ^70^ domains simulated with CHARMM22*/TIP3P at 320, 348, 379, 413 and 450 K with five replicas each, 62 ms in total. The five temperatures supervise the Gibbs–Helmholtz fields directly. Twelve fast-folding proteins simulated with CHARMM22* at 350 K (about 9 ms in total) ^12,57^ were used only for kinetic evaluation. The 1,400 proteins of ATLAS ^43^ were used only for the teacher-swap control, with CHARMM22*, CHARMM36m and a99SB-disp simulations as alternative teachers, and for the occupancy analysis of the reference ensembles. Ligand-bound systems were trained on separate simulation data for the ligand pathway, and claims about surpassing the teacher are restricted to ligand-free proteins. Protein Data Bank and AlphaFold database structures initialized the trunk through the Boltz-2 weights ^31^.

### Experimental corpus

Training used nine modalities, each restricted to its training split: backbone and side-chain chemical shifts, relaxation-derived order parameters, scalar couplings and hydrogen-exchange rates from the BMRB ^71^; 5,715 SAXS datasets from SASBDB ^37^; about 14,000 NMR ensembles from the PDB (for PRE, NOE and RDC restraints); wild-type melting temperatures and folding free energies from ProThermDB ^72^ and FireProtDB; and 25 cryo-EM particle sets from EMPIAR ^73^. Thermodynamic fields were supervised with protein-family splits of PKAD ^40^ (about 1,350 sites, 60/40 split), calorimetric data for about 600 proteins (50/50 split) and denaturant *m* values for about 1,200 entries (50/50 split). Datasets marked evaluation-only never enter a loss: the mega-scale stability set ^39^ (776,000 mutations), 217 ProteinGym assays ^55^, staphylococcal nuclease Δ+PHS buried sites ^51^, 140 rare-state populations from CEST and *R*_1*ρ*_ relaxation dispersion, 90 exchange, 120 folding-rate and 60 chevron systems, about 1.2 × 10^5^ double-mutant pairs, cosolvent *m* values for about 45 proteins, 26 external benchmarks, and the four held-out modalities (90 DEER pairs, 45 smFRET systems, 30 high-pressure NMR proteins, and 600 room-temperature or multi-temperature crystallographic entries).

### Cohorts and leakage control

Sequence isolation removed whole CATH superfamilies and Pfam clans and required less than 30% identity to any training sequence (MMseqs2^74^); this rule defines the sequence-isolated cohort (IH). The test partition (TP), which carries the primary criterion, was fixed by homology partitioning of the candidate pool before evaluation; candidates that fail its homology filter form TP-H, which is reported separately and excluded from the primary criterion. An audit of the 120 TP proteins of the reference subset against training sets frozen at two cut-off dates (1 June 2023 and 31 December 2024) found no test chain with a sequence identical to a training chain (median maximum full-length identity 0.28), and retraining with either training set changed the error of every one of the 120 proteins by less than twice the resampling noise (mean difference *<* 10^−4^). The cross-laboratory cohort (XL) holds proteins measured by at least two independent laboratories, instruments or beamlines, and its replicate spread defines the experimental reproducibility ceiling. A 5% manual audit of automatically screened candidates was correct in 95% of 65 checks (Extended Data Fig. 2c). For the reference-ensemble comparison, a subset of 360 soluble proteins (IH 180, TP 120, XL 60) was simulated with all four force fields. Forward-model isolation is described below. The public benchmark (below) applies its own identity filter and two further leakage controls.

### Public experimental benchmark

The benchmark comprises 13,135 records on proteins with at most 30% sequence identity to any training protein, none of which entered alignment: backbone ^15^N chemical shifts (525 records), backbone *S*^2^ (76) and H–N RDCs (105) from 702 BMRB entries ^71^; Guinier radii of gyration (333 records, 202 proteins) from SASBDB ^37^; ensemble radii of gyration (215 records, 154 entries) from the Protein Ensemble Database ^38^; 1,000 held-out structure-factor amplitudes, one per PDB entry; 10,505 single-mutation stabilities in nine domains of the mega-scale dataset ^39^ (AMFR, CBPA2, DNJA1, EPHB2, NKX31, PKN1, SRBS1, UBE4B and UBR5), for which Tsuboyama records and their ProteinGym ^55^ re-release were merged and checked, and whose test domains have less than 30% identity to any training sequence over at least 80% of their length; 76 site p*K*_a_ values in 21 proteins from PKAD ^40^; and 300 apparent melting temperatures of 298 proteins from the Meltome atlas ^41^. The nine domains, their mutations and all other benchmark records were excluded from training, model selection and the optimization of the polarizable arms. Every method was scored on identical records with the scoring forward models described below; errors are absolute differences per record. The main analysis weights each protein (or BMRB entry) equally; per-record weighting is reported alongside it. Measurement families (NMR, scattering, ensemble archives, crystallography, mutational stability and condition-dependent thermodynamics) were compared by paired protein-level ratios with Holm correction across the six force-field and generative comparators. Two leakage controls used backbone ^15^N shifts: a retrospective grouping of BMRB sequences by first release before or after 1 January 2025 (525 and 151 sequences), and retraining from random rather than Boltz-2 initialization with the same budget (151 sequences, three seeds); both were evaluated against a non-inferiority margin of 1.10 on the error ratio (one-sided 95% bound). Force-field errors were checked for sampling convergence by replica exchange with solute tempering ^42^ (four ladders of eight replicas, 1 *µ*s each, exchanges attempted every 2 ps; 37 proteins, split-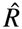 and effective-sample-size diagnostics) and by independent 3 × 1 and 3 × 10 *µ*s simulations (30 proteins).

### Reference ensembles

For the 360 proteins of the reference subset, and for the occupancy analysis on 1,400 ATLAS proteins ^43^, each protein is represented by a computed reference ensemble of six conformational components with reference occupancies. Thirteen readouts (backbone ^15^N and side-chain ^13^C shifts, *S*^2^, ^3^*J*_HNHα_, PRE intensity ratios, SAXS radii, smFRET efficiencies, DEER distances, HDX fractions at 30 s, cryo-EM class shares, crystal amplitudes, local folding free energies and pressure volumes) are forward-modelled from each component and combined by the occupancies; one to three public entries per readout (BMRB, SASBDB, PDB and published datasets, listed with the source data) anchor the forward models. Antaeus and the four force fields are scored per protein against these references with the metrics listed in Extended Data Fig. 5. These readouts are computed references, not measurements; they extend held-out readout types to every protein of the subset.

### Trunk and slow-mode encoder

The trunk is a Pairformer with 48 blocks, single-representation width 256 and pair width 128, initialized from Boltz-2 (ref. 31). Each block applies outgoing and incoming triangle multiplicative updates, starting- and ending-node triangle attention (four heads), pair-biased single attention (16 heads) and SwiGLU transitions. A multiple sequence alignment (depth 512) enters through row and column attention. The trunk never receives *c*. The slow-mode encoder *ψ*_*θ*_ maps a conformation to *z* through residue-level geometric features, two equivariant graph convolutions on a *k*-nearest-neighbour graph (*k* = 24), attention pooling with 32 learnable query slots (one per latent dimension) and a whitened linear readout. It is trained on time-lagged pairs (*τ* = 2 ns) to maximize the VAMP-2 score ^32^

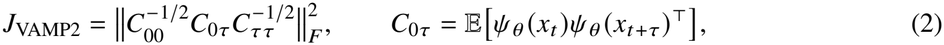

which spans the leading singular functions of the transfer operator. Slot binding makes each latent dimension traceable to a set of residues, which the distillation step uses to assign corrections to chemical environments.

### Thermodynamic fields and the identity layer

The field head (four layers, width 192) takes *z*, the pooled trunk representation and titratable-site embeddings and outputs six condition-independent fields: the enthalpy *H*_0_(*z*) and entropy *S*_0_(*z*) at *T*_0_, the heat capacity *C*_*p*_ (*z*), a microscopic p*K*_*a,i*_ (*z*) for each titratable site *i*, a denaturant *m* (*z*) and a volume change Δ*V* (*z*). Dropout is disabled in this head so that analytical derivatives are deterministic. The identity layer combines the fields with *c* through exact relations. Temperature enters through Gibbs–Helmholtz with constant heat capacity,

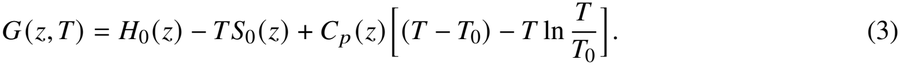

Protonation enters through the binding polynomial over microstates *ν* ∈ {0, 1}^n^,

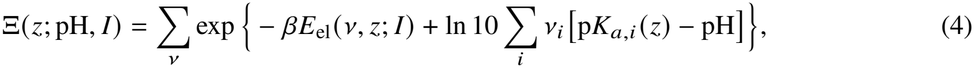

with screened Coulomb coupling

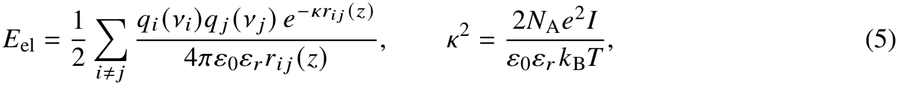

where *r*_*ij*_ (*z*) are mean site distances computed from decoded conformations and *q*_*i*_ are fixed chemical charges. Microstates are enumerated exactly for up to 18 sites; larger sets are split by spectral clustering of |*E*_el_| into weakly coupled clusters, enumerated within clusters and coupled by a self-consistent mean field with a second-order correction. Denaturant and pressure enter linearly within each conformation. The free energy is

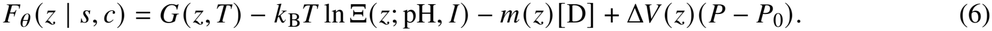

Every condition derivative is analytical: effective enthalpies, proton uptake Δ*n*_H_ = −(ln 10 *k*_B_*T*)^−1^ *∂*Δ*F*/*∂*pH (Wyman linkage ^33^), *m* = −*∂*Δ*F*/*∂* [D] and Δ*V* = *∂*Δ*F*/*∂P*, and Maxwell relations hold exactly.

### Decoder and kinetics

The decoder is a conditional flow-matching model ^34^ with 12 SE(3)-equivariant layers (scalar width 256, vector channels 3 × 64), conditioned on *z* and the trunk representation through adaptive layer normalization, and trained with

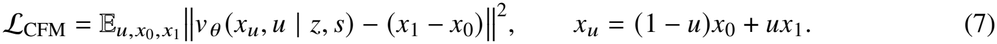

Sampling integrates 32 Euler steps with one soft bond-geometry projection per step. Protonation microstate and temperature modulate within-state geometry through the training data, but they do not change state populations, which come only from *F*_*θ*_. Kinetics follow the Smoluchowski equation on the latent landscape ^35,36^: the committor *q* solves 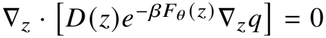 with *q* = 0 on state A and 1 on state B. The diffusion tensor is parameterized as *D* = *LL*^⊤^+*ϵI* from a predicted Cholesky factor and scaled by the viscosity of water, *D* (*z, T*) = *D* (*z, T*_0_) (*T* /*T*_0_) *η*(*T*_0_)/*η*(*T*). It was initialized from short-time displacements in mdCATH and refined in stage 4 against relaxation and folding-rate data from the training split. The equation is discretized by finite volumes on 512 latent anchors with Voronoi cells and solved by conjugate gradients; rates follow from the reactive flux, and implied timescales from the spectrum of the corresponding transition matrix.

### Differentiable forward models and error model

Thirteen forward operators *A*_*m*_ map a weighted ensemble 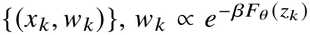, to observables. For ensemble-averaged observables, *ŷ*_*m*_ = ∑_*k*_ *w*_*k*_ *h*_*m*_(*x*_*k*_), and the gradient with respect to the free energy is a covariance, *∂ŷ*_*m*_/*∂F*_*θ*_ (*z*_*k*_) = −*βw*_*k*_ [*h*_*m*_(*x*_*k*_) − *ŷ*_*m*_]; this is the channel through which measurements reshape the landscape. Thermal stability and pressure volume changes are read directly as derivatives of *F*_*θ*_. Training forward models were a neural chemical-shift model trained only on the training split of the BMRB, a differentiable Debye sum for SAXS, an explicit open-state model for HDX with intrinsic rates ^75^, vector autocorrelation for *S*^2^ (ref. 76), power-averaged distances for PRE and NOE, alignment-tensor fits for RDC, Karplus relations ^77^ for *J* couplings, two-state integration for melting and CTF-convolved projection for cryo-EM. Scoring always used a different family: SHIFTX+ (the structure-only module of SHIFTX2 (ref. 78) with homology lookup disabled), SPARTA+ ^79^ and CheShift ^80^ for chemical shifts (main text reports their mean), CRYSOL ^81^ and FoXS ^82^ for SAXS, a Bayesian protection-factor model for HDX and three independent Karplus parameterizations for *J* couplings. Test proteins found in the published training sets of SHIFTX+ or SPARTA+ were removed from all cohorts. Analytical observables (*S*^2^, PRE, NOE, RDC and *J*) depend on no learned predictor and form an evidence chain independent of forward-model bias. Held-out modalities used rotamer-library convolution of spin labels for DEER ^83^, dye–linker models for smFRET ^84^, volume integration for Δ*V* and ensemble-averaged structure factors for crystallography. Errors were normalized per modality as 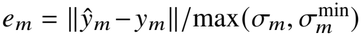, with noise floors 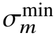 that prevent precise modalities from dominating, and passed through a Huber loss (*δ* = 3). Calibratable instrument parameters (per-nucleus offsets and scales, hydration-shell contrast, buffer subtraction, labelling flexibility and defocus) were inferred jointly in stage 2 and frozen afterwards. The scorer-exchange matrix (Extended Data Fig. 3b) trains and scores every combination of three chemical-shift families.

### Training curriculum and losses

Training proceeds in six stages (840,000 steps). Stage 0 (400,000 steps; batches of 32 domains with 8 time-lagged pairs each) trains the trunk, encoder and decoder on mdCATH with the VAMP-2 and flow-matching objectives. Stage 1 (80,000 steps) adds the field head, supervised with weak free-energy labels from simulation and with the training splits of PKAD, calorimetry and *m* values. Stage 2 (120,000 steps; 16 systems with 64 decoded conformations each) aligns to the nine experimental modalities. Stage 3 (60,000 steps) trains on pairs of conditions for the same protein to enforce consistency across conditions. Stage 4 (60,000 steps) adds the diffusion-tensor head with kinetic observables. Stage 5 runs the student–teacher loop. The total loss is

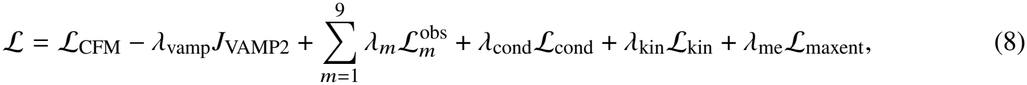

with *λ*_vamp_ = *λ*_*m*_ = 1, *λ*_cond_ = 2, *λ*_kin_ = 0.5 and *λ*_me_ = 100, the start of the plateau in a five-point scan (Extended Data Fig. 7a, B9). We used AdamW ^85^ (*β* = (0.9, 0.95), weight decay 0.01), peak learning rates of 10^−3^ (stage 0), 3 × 10^−4^ (stages 1–4) and 10^−4^ (stage 5) with 8,000 warm-up steps and cosine decay to 1%, gradient clipping at 1.0, an exponential moving average of weights (decay 0.999) used for all evaluation, and bf16 mixed precision with fp32 accumulation in triangle operations. Training ran on 64 H100 GPUs (eight nodes, ZeRO-2) for about 84,000 GPU hours.

### Experimental alignment

Stage 2 maximizes, over the trainable parameters,

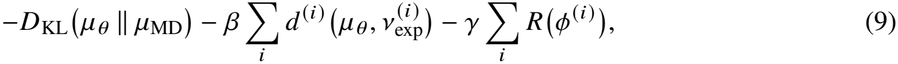

where *µ*_MD_ is the pretrained prior, *d* ^(*i*)^ the noise-normalized discrepancy for modality *i* and *R* a regularizer on its instrument parameters *ϕ*^(*i*)^. Alignment acts on the distribution over *z* rather than over atomic coordinates, and a discriminator that takes sequence and conditions as input is shared across all systems, which allows sparse measurements on thousands of proteins to inform one landscape. Gradients through the decoder were estimated by adjoint matching. Unfreezing is staged: stage 2 updates the field head and the instrument parameters, and stage 3 releases all modules for cross-condition training; full fine-tuning from the start and low-rank adaptation were both worse (Extended Data Fig. 7a, B11). The maximum-entropy anchor L_maxent_ penalizes departures from the prior that the data do not require and prevents ensemble collapse. For the nine leave-one-modality-out replicas, one modality was removed from every loss and all else kept fixed.

### Inference

Given (*s, c*), one forward pass gives the fields, the identity layer gives *F*_*θ*_ on 512 latent anchors (Sobol points on the three slowest directions with conditional means elsewhere), and 64 conformations are decoded per anchor (*K* = 32, 768 samples, chosen from the sampling-budget scan of Extended Data Fig. 6d, D8). Populations, free-energy differences, condition derivatives, rates and observables with prediction intervals are read out from the same samples. ΔΔ*G* is the difference of two forward passes (wild type and mutant), so forward and reverse predictions are antisymmetric by construction. Prediction intervals combine a five-member deep ensemble ^86^ with a Laplace approximation on the field head.

### Reverse distillation

The corrected force field is *U*_*φ*_ = *U*_0_ + *φ*^⊤^*T* (*x*), where *U*_0_ is CHARMM22* and *T* collects three linear families: residue-specific CMAP corrections on 24 × 24 grids for 20 amino acids (11,520 grid values), sixth-order Fourier series in *χ*_1_ and *χ*_2_ for 18 residues (432 coefficients) and 40 NBFIX pairs in five classes (cation–*π*, salt bridge, aromatic stacking, hydrophobic contact and protein–water; eight pairs each) parameterized by *C*_12_*r* ^−12^ − *C*_6_*r* ^−6^ rather than (*ε, σ*). Linearity in *φ* makes the corrected force fields an exact exponential family, so the relative-entropy objective

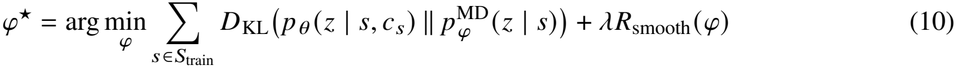

is convex, with gradient 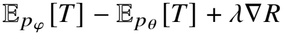 and Hessian 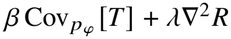. We solved it by trust-region Newton steps with the explicit Hessian (about 12,000 parameters). *R*_smooth_ penalizes periodic second differences of the CMAP grids, order-weighted Fourier coefficients and the *l*_2_ norm of NBFIX changes. Each of 12 outer iterations ran short simulations with the current *U*_*φ*_ (360 systems, eight replicas of 20 ns each, Langevin dynamics with *γ* = 1 ps^−1^, 4-fs steps with hydrogen mass repartitioning, Monte Carlo barostat at 1 bar, particle-mesh Ewald with a 1.0-nm real-space cutoff, frames every 10 ps) and reweighted samples from the last four iterations with MBAR ^87^. Steps were rejected and the trust region tightened when the minimum MBAR effective sample size fell below 50. The resulting parameters are written as OpenMM ^88^ CMAPTorsionForce and pair-type entries and as GROMACS ^89^ dihedral tables and pairtypes. Distillation ablations (F1–F13; Extended Data Fig. 9a,b,d and Supplementary Fig. 20) vary the parameter subset, objective, regularization strength, number of training proteins, refresh frequency and base force field, and include distillation from the unaligned model (F7) and random corrections of matched magnitude (F8). Contributions of the three families are Shapley values over all eight on/off combinations.

### Student–teacher loop and the preregistered rate

Round *r* consists of four steps. (1) Teacher update: distil *φ*^(*r*)^ from the frozen student. (2) Prior refresh: reweight existing mdCATH frames by exp(−*βφ*^(*r*)⊤^*T*) domain by domain, and resimulate domains whose Kish effective-sample fraction ^90^ falls below 0.3 (16% of domain–temperature pairs; Extended Data Fig. 9e). A further 100 random domains are resimulated regardless, to validate reweighting against direct simulation. (3) Student retraining from the stage-0 weights, with the same experimental data, splits, hyperparameters and anchor as round 1, so that improvement can come only from the better teacher. (4) Freezing and evaluation on the unchanged test sets, with corrected-force-field simulations of 60 validation proteins. Corrected force fields were validated in new simulations after round 3. The loop was then continued to round 8 on three base force fields (CHARMM22*, CHARMM36m and a99SB-disp), and its gap *D*^★^ was evaluated after every round as the mean Kullback–Leibler divergence between the force-field ensembles and the reference ensembles of 120 proteins, resolved into six interaction classes (cation–*π*, salt bridge, aromatic, aliphatic, backbone and other contacts). The gap stopped changing by round 6 for all three base force fields.

Theory. Let *E* = {*q* : E_*q*_ [*f*] = *y*} be the set of distributions consistent with the training measurements and 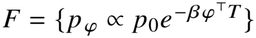 the corrected-force-field family. Alignment and distillation are, respectively, an I-projection *q* ^(*r*)^ = arg min_*q*∈*E*_ *D*_KL_(*q*∥ *p*_*φ*^(*r*−1)^_) and an M-projection 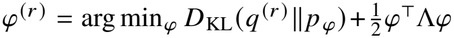 (ref. 65). Theorem 3 (Supplementary Section 15) shows that, for Λ ≻ 0: (i) the joint objective *J*_*r*_ is non-increasing and converges; (ii) every fixed point satisfies moment-matching conditions, and the functional-form gap 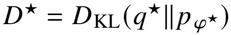 vanishes as Λ → 0 if and only if some force field in *F* satisfies all constraints; (iii) near a non-degenerate fixed point, *φ*^(*r*)^ − *φ*^★^ = *M* (*φ*^(*r* −1)^ − *φ*^★^) + *o*(·) with

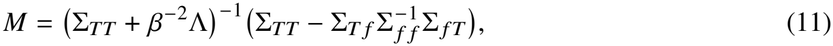

whose eigenvalues tend to 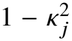, where *κ* _*j*_ are canonical correlations between force-field features *T* and observables *f*; and (iv) inexact projections that raise the objective by at most *η* per step give *J*_*r*_ − *J*^★^ ≤*ρ*^*r*^ (*J*_0_ − *J*^★^) + *η*/(1 − *ρ*). Without the anchor (*E* equal to the whole simplex), the parameters perform a random walk whose variance grows linearly with the number of rounds (Supplementary Section 15). Before round 2, we estimated Σ blocks from round-1 samples with *β*^−2^Λ = 0.05*I*, obtained 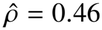, and registered the predicted error trajectory 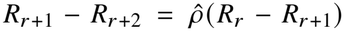 with a 90% band from 42-block bootstrap resampling of the covariance estimates. Four controls were run independently: no experimental anchor (L1), a random teacher with corrections of matched norm (L2), direct fitting of the same parameters to experiment with equal compute (L3) and a CHARMM36m base force field (L4). For the eight-round loops, a geometric model *D*_*r*_ = *D*_∞_ + (*D*_0_ − *D*_∞_) *ρ*^*r*^ was fitted to rounds 0–3 by ridge-regularized least squares (penalty 0.035; rates changed by at most 0.02 over penalties from 0.02 to 0.1) and extrapolated to *D*_∞_ before later rounds were compared with it. Calibration bands for the ratio of successive improvements were derived from 31–60 calibration proteins per round pair. *D*^★^ was decomposed by deleting constraint groups or interaction classes and refitting (Extended Data Fig. 9j).

### Polarizable arms

Four versions of CHARMM36m were run through the same loop, on the same 120 proteins and 60 validation proteins, with the same compute: fixed charges (arm A); classical Drude oscillators ^67,68^ on the side chains of Lys, Arg, Phe, Tyr, Trp and His (arm B); the same number of Drude sites on Leu, Ile, Val and Met (arm C); and Drude oscillators on all 12 eligible residue types (arm D). Reference-ensemble gaps were compared per interaction class with arm A as reference, with 95% intervals from protein bootstrap. Mutational ΔΔ*G* for the nine held-out domains of the public benchmark were computed with each arm’s parameters by alchemical free-energy calculations and grouped by the class of the wild-type residue (basic or aromatic, 2,083 mutations; aliphatic, 3,378; other, 5,044); the double-dissociation interaction is the between-class difference of the per-domain B−C error difference. Interaction energies of 24 cation–*π* and 162 salt-bridge dimers were compared with the coupled-cluster references of the side-chain–side-chain interaction subset of the BioFragment Database ^69^. For the 500 held-out crystal reflections, the amplitude error of each arm was compared with arm A as a function of the number of cation–*π*, salt-bridge and aromatic contacts per protein (load), and the load-by-arm interaction was estimated as (B−A)−(C−A) between high- and low-load proteins. The two confirmatory interactions were tested with Holm correction.

### T4 lysozyme L99A three-state analysis

Antaeus was run at 11.5 °C and pH 5.5, matching the CEST experiments ^44^. Latent clustering resolved three states (E, B and I), each represented by ten conformers whose weights follow from their free energies. Chemical shifts of 15 probes (11 backbone ^15^N and four side-chain ^13^C) were computed for every conformer with SHIFTX+ and averaged within states, and state differences B−E and I−E were compared with the CEST values from three-state fits with 13 and 15 probes.

### Theorems 1 and 2

#### Theorem 1

(Supplementary Section 4): with *F*_*θ*_ given by equation (6), *∂F*_*θ*_ /*∂*pH = ln 10 *k*_B_*T* ⟨*n*_H_⟩(*z*), all Maxwell relations hold, and if the field errors are bounded by *ε*_*H*_, *ε*_*S*_, *ε*_*C*_ and *ε* _*p*_, then |*δF*_*θ*_ | ≤ *ε*_*H*_ +*Tε*_*S*_ + *ε*_*C*_ | (*T* −*T*_0_) −*T* ln(*T* /*T*_0_) | +ln 10 *k*_B_*T n ε* _*p*_ at any temperature and pH. Theorem 2 (Supplementary Section 13): if two ensembles over *K* states reproduce the same observables *O* and both lie within a Kullback–Leibler ball of radius *ε* around the prior, then any target functional *g* differs between them by at most 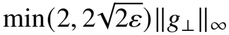, where *g*_⊥_ is the component of *g* in the null space of [*O*; **1**^⊤^]. The bound defines how much freedom remains after fitting, and the expected reduction of ∥*g*_⊥_∥_∞_ is the acquisition function for active selection (Extended Data Fig. 10f,g).

### Reference molecular dynamics

CHARMM22*/TIP3P ^28^, Amber ff19SB/OPC ^30^, CHARMM36m/TIP3P ^29^ and a99SB-disp/TIP4P-D ^7^ were each run for three independent 1-*µ*s replicas on the 360-protein reference subset with OpenMM ^88^, using 4-fs steps with hydrogen mass repartitioning, a Langevin integrator, a Monte Carlo barostat at 1 bar, particle-mesh Ewald electrostatics with a 1.0-nm cutoff and the experimental temperature, pH-appropriate protonation states and salt concentration of each measurement. DES-Amber and ff14SB were run on 60 TP proteins (Supplementary Fig. 32). Umbrella sampling for T4 lysozyme L99A used 40 windows of 20 ns along the E-to-B path, analysed with MBAR. Corrected-force-field simulations used identical settings.

Peptide benchmarks used replica-exchange simulations.

### Comparators and baseline reproduction

The roster contained 120 methods in 13 classes (Extended Data Fig. 2d): teacher and modern force fields (4), extended force fields (2), coarse-grained models (4), ensemble generators including BioEmu, BioEmu2, AlphaFlow and aSAMt (14), disorder-specific models (7), MSA perturbation (5), experiment-guided methods (6), structure prediction (8), flexibility descriptors (5), mutation language models (13), stability models (10), p*K*_a_ and pocket predictors (22) and task-specific methods (20). Every baseline used its authors’ recommended configuration with a recorded tuning budget. Twenty-one comparators were reproduced on their original tasks before use (Supplementary Fig. 28), and matched-compute comparisons are reported. Two evaluation layers were used. Full-cohort comparisons (Fig. 2 and the remaining panels of Figs 3 and 4) score Antaeus and the methods shown on every system that has the relevant measurement. The full-roster comparison (Fig. 1f, Figs 3a,c,e and 4f,h, Extended Data Fig. 4 and Supplementary Fig. 1) scores every applicable method on the common test objects for which all roster methods produced output, 8–44 systems per task and cohort, so that every method is compared on identical inputs; ranks are reported for all 81 tasks, and summaries over tasks (Extended Data Fig. 4b–d) use the 55 tasks scored for five or more methods. Methods flagged as using test data at inference are kept in the ranking and identified. Main-figure panels give the rank of Antaeus in the full roster with the best method of each task; complete results, including tasks Antaeus loses, are in Supplementary Tables 1–3. Inference-time guidance, Bayesian–maximum-entropy reweighting ^23^ and metainference ^22^ were also run with access to each test system’s own data (Extended Data Fig. 7).

### Task-specific analyses

Two-state systems were defined by experimental structures projected into the latent space, and populations were taken from basin assignment. Rare-state populations were compared on a log scale, with unsampled states assigned a Jeffreys half count in 10^4^ samples. Cryptic pockets were detected as volume increases above 0.7 of the holo volume, giving *p*_open_ as the fraction of samples above threshold. Melting temperatures were the midpoints of the folded fraction from *F*_*θ*_, and van ’t Hoff enthalpies were fitted to predicted curves. Apparent p*K*_a_ values were read from the binding polynomial averaged over the ensemble. Scaling exponents *ν* were fitted to internal distance profiles. Tanford *β*_*T*_ was computed as *m* _*f*_ /(*m* _*f*_ + *m*_*u*_) from chevron arms. Contact order followed ref. 91, Markov state models were built from trajectories, and Chapman–Kolmogorov tests used lags of 1, 2 and 3 units ^58^. Double-mutant coupling energies were ΔΔ*G* _*ab*_ − ΔΔ*G* _*a*_ − ΔΔ*G*_*b*_.

### Statistics

Cohort-level intervals were obtained from 20,000 bootstrap resamples blocked by CATH topology (1,000 protein-family block resamples in figure panels), with bias-corrected and accelerated percentiles ^92^. Parameter intervals (CMAP and NBFIX) and loop diagnostics used 42 independent blocks. Paired comparisons with the best force field and with the teacher used two-sided Wilcoxon signed-rank tests with Hodges–Lehmann effect sizes. Nine preregistered claims (Theorems 1–3, calibration, Wyman linkage, loop rate, held-out modalities, distillation efficacy and external benchmarks) were tested with Holm–Bonferroni control of the family-wise error rate at 0.05 (ref. 93). The 30 headline axes and 81 tasks were tested with Benjamini–Hochberg control of the false-discovery rate at 0.05 (ref. 94). Ablations carry no significance claims and are compared with the 95th percentile of the difference between five independent reruns (0.0086 normalized units). Calibration used expected calibration error over nominal coverages from 0.5 to 0.99.

### Preregistration and freezing

All training, the nine leave-one-modality-out replicas and all ablations were completed and tuned on IH only. Weights, forward-model parameters, state definitions, uncertainty estimators, cohort lists, atlas system lists, analysis scripts and seeds were then frozen, and a SHA-256 hash of the threshold file was recorded. Distillation parameters were frozen before TP, TP-H, XL and the distillation validation set were unblinded and analysed in a single run. The audit command re-verifies the hash before reporting any threshold–result pair, and all thresholds, including those not met, are reported (Supplementary Table 1).

### Compute

The project used about 314,000 H100 GPU hours, of which about 169,000 were molecular dynamics (reference simulations, distillation inner loops, umbrella sampling, condition scans, external benchmarks and corrected-force-field validation) and 145,000 were training (84,000), evaluation (29,000) and ablations (32,000; 116 configurations with five repeats each). A scaling study over 35–420 million parameters and 125–5,398 pretraining domains gave ln *E* = 1.04 − 0.034 ln *P* − 0.174 ln *N* (*R*^2^ = 0.91), so data were about five times as valuable as parameters at this scale (Extended Data Fig. 6c).

## Data availability

Pretraining data are available from mdCATH. Experimental data are available from BMRB, SASBDB, the Protein Ensemble Database, PDB, EMPIAR, ProThermDB, FireProtDB, PKAD, the Meltome atlas, ProteinGym and the BioFragment Database under their respective licences. Cohort lists (IH, TP, TP-H and XL), task definitions, source data for all figures and the Supplementary Tables are provided with this paper.

Distilled force-field corrections for each round and the parameters of the four polarizable arms are provided as OpenMM XML and GROMACS itp files.

## Code availability

The source code for Antaeus, including the model architecture, training pipeline, experimental alignment, thermodynamic conditioning, ensemble generation, mutational analysis and reverse distillation for force-field refinement, is available coming soon.

### Acknowledgements

This work was supported by the National Key R&D Program of China (grant no. 2023YFB3210305) and the National Natural Science Foundation of China (grant no. 82302191).

## Author contributions

Siyuan Ma conceived the study, developed the Antaeus framework and led the computational experiments. Sunan Tian developed the thermodynamic modelling framework and contributed to the molecular dynamics simulations and force-field refinement. Yanze Li designed the experimental validation strategy, curated the experimental datasets and performed the statistical analyses. Qungying Li contributed to experimental alignment, independent benchmark evaluation and the analysis of conformational and thermodynamic properties. Siyuan Ma, Sunan Tian, Yanze Li and Qungying Li contributed equally to this work.

Zhikang Chen contributed to the analysis of conformational landscapes and folding kinetics. Qixin Zhang contributed to model implementation, distributed training and computational optimization. Zhiguang Chen contributed to data curation, quality control and validation of structural observables. Haowei Wang contributed to the analysis of mutational stability and the biological interpretation of the results. Kanglu Zhao contributed to the analysis of molecular interactions and force-field corrections. Yun Liu contributed to the evaluation of protein ensembles and the analysis of condition-dependent conformational changes.

Xiangfei Han supervised the investigation of molecular interactions and electronic polarization. Tingting Zhu supervised the development of the machine-learning methodology, uncertainty quantification and statistical validation. Yang Liu supervised the computational framework, model development and large-scale evaluation. Dacheng Tao provided overall scientific direction and supervised the theoretical development and research design.

Siyuan Ma wrote the original manuscript with contributions from Sunan Tian, Yanze Li and Qungying Li. Xiangfei Han, Tingting Zhu, Yang Liu and Dacheng Tao jointly supervised the study and revised the manuscript. All authors contributed to the interpretation of the results and the revision of the manuscript.

## Additional information

**Supplementary Information** is available for this paper. It contains Supplementary Figs. 1–40 and Supplementary Tables 1–16, together with their corresponding analyses, organized into 15 supplementary sections covering the proofs of Theorems 1–3, forward models, evaluation cohorts, comparators and implementation details.

---

**Extended Data Fig. 1.**
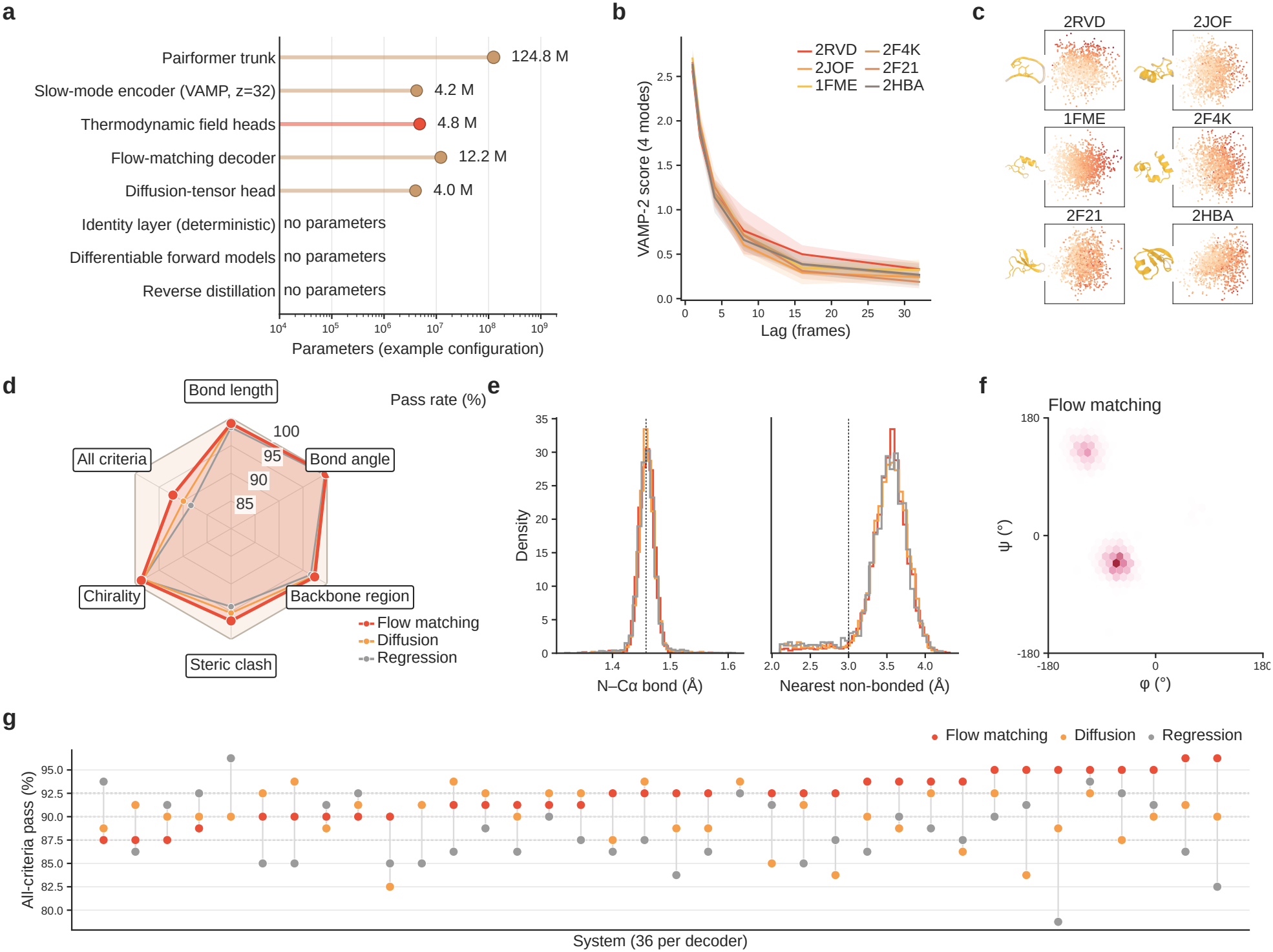
Architecture, latent coordinates and geometric validity. **a**, Trainable parameters per module; the identity layer, forward models and distillation step have none. **b**, VAMP-2 score of the four slowest latent modes against lag time for six fast-folding proteins (mean ±s.d.). **c**, Samples projected on the two slowest latent coordinates for the same proteins, coloured by time along trajectories, with representative structures. **d**, Pass rates of decoded structures for bond length, bond angle, steric clash, backbone region, chirality and all criteria together, for flow-matching, diffusion and regression decoders. **e**, Distributions of N–C*α* bond lengths and nearest non-bonded distances (dashed lines, reference values). **f**, Backbone dihedral distribution of flow-matching samples. **g**, All-criteria pass rate per system for the three decoders (36 systems). Per-residue-class dihedrals are shown in Supplementary Figs 22 and 23.

**Extended Data Fig. 2.**
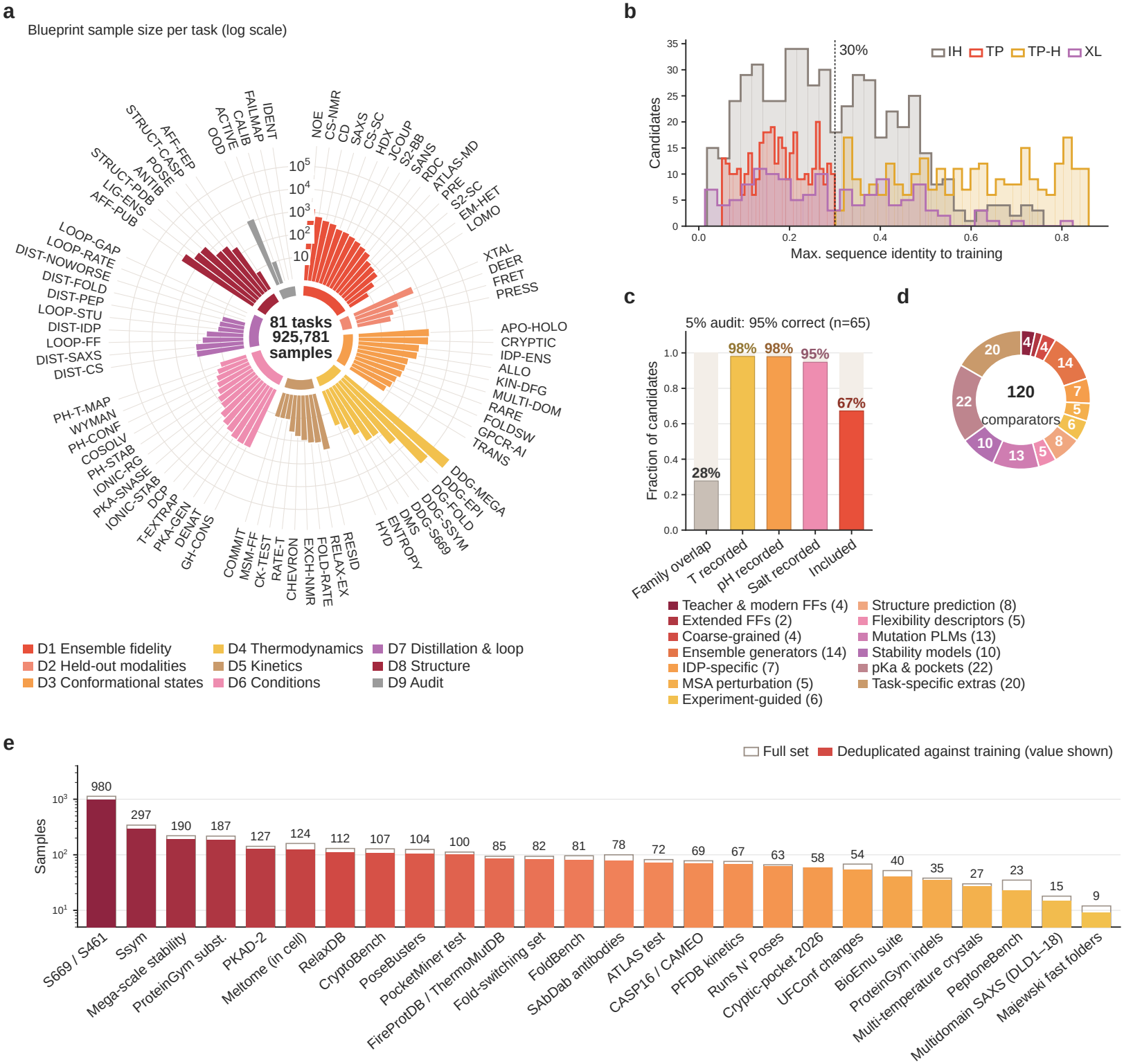
Cohorts, screening audit, comparators and external benchmarks. **a**, The 81 tasks grouped into nine capability dimensions, with sample size per task (log scale); 925,781 evaluation samples in total. **b**, Maximum sequence identity to the training set for candidates in IH, TP, TP-H and XL; dashed line, 30% threshold. **c**, Screening funnel for test candidates (family overlap, recorded temperature, pH and salt, inclusion) and a 5% manual audit (95% correct, *n* = 65). **d**, The 120 comparators in 13 classes. **e**, Sample sizes of the 26 external benchmarks before (outline) and after (filled) deduplication against training data. Antaeus ranks per benchmark are given in Supplementary Fig. 31 and Supplementary Table 3.

**Extended Data Fig. 3.**
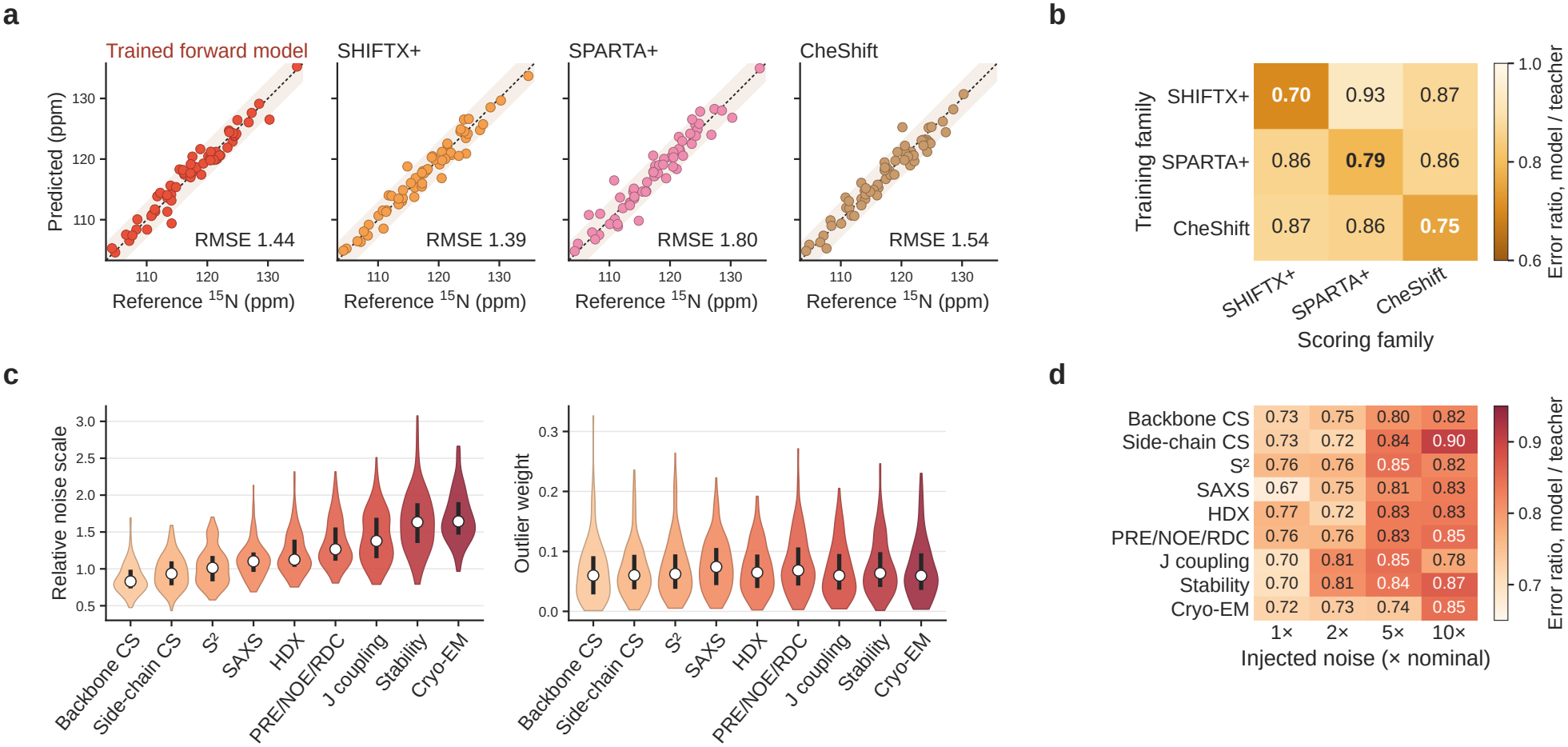
Forward models: accuracy, scorer-family exchange and error parameters. **a**, Predicted against reference ^15^N chemical shifts for the trained forward model and the three scoring families (SHIFTX+, SPARTA+, CheShift) on held-out structures. **b**, Error of Antaeus relative to the teacher for every combination of training and scoring family; diagonal, matched families. **c**, Inferred relative noise scales and outlier weights per training modality. **d**, Error relative to the teacher after injecting 1–10 times the nominal measurement noise into training data.

**Extended Data Fig. 4.**
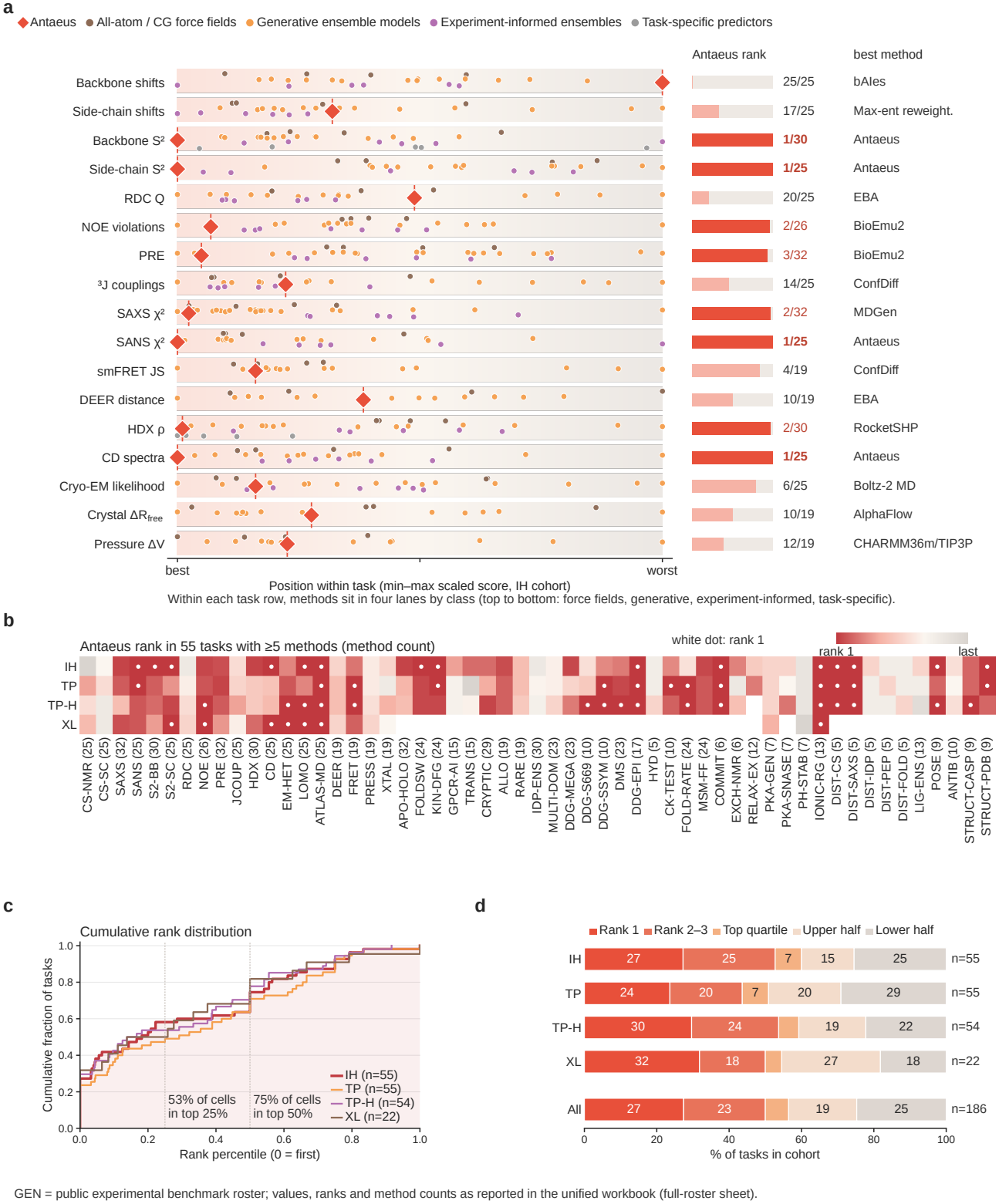
Full roster: every method, task and cohort. **a**, Ensemble readouts against experiment in the IH cohort. Each row is one task; methods are placed by their min–max scaled score (left, best) in four lanes by class (force fields, generative ensemble models, experiment-informed ensembles, task-specific predictors); diamonds, Antaeus; right, rank of Antaeus among all methods (bar length, fraction of methods it outranks) and the best method. **b**, Rank percentile of Antaeus (0, first) in the 55 tasks scored for five or more methods, in each cohort (number of methods in brackets; white dots, rank 1; blank, task not scored in that cohort). **c**, Cumulative distribution of the rank percentile per cohort, with the fraction of task–cohort combinations in the top quarter and top half. **d**, Share of tasks in which Antaeus ranks first, second or third, in the top quarter, upper half or lower half, per cohort and overall (*n*, task–cohort combinations). Ranks for every ranked task are given in Supplementary Fig. 1, and values and method counts for all 81 tasks in Supplementary Tables 1 and 2.

**Extended Data Fig. 5.**
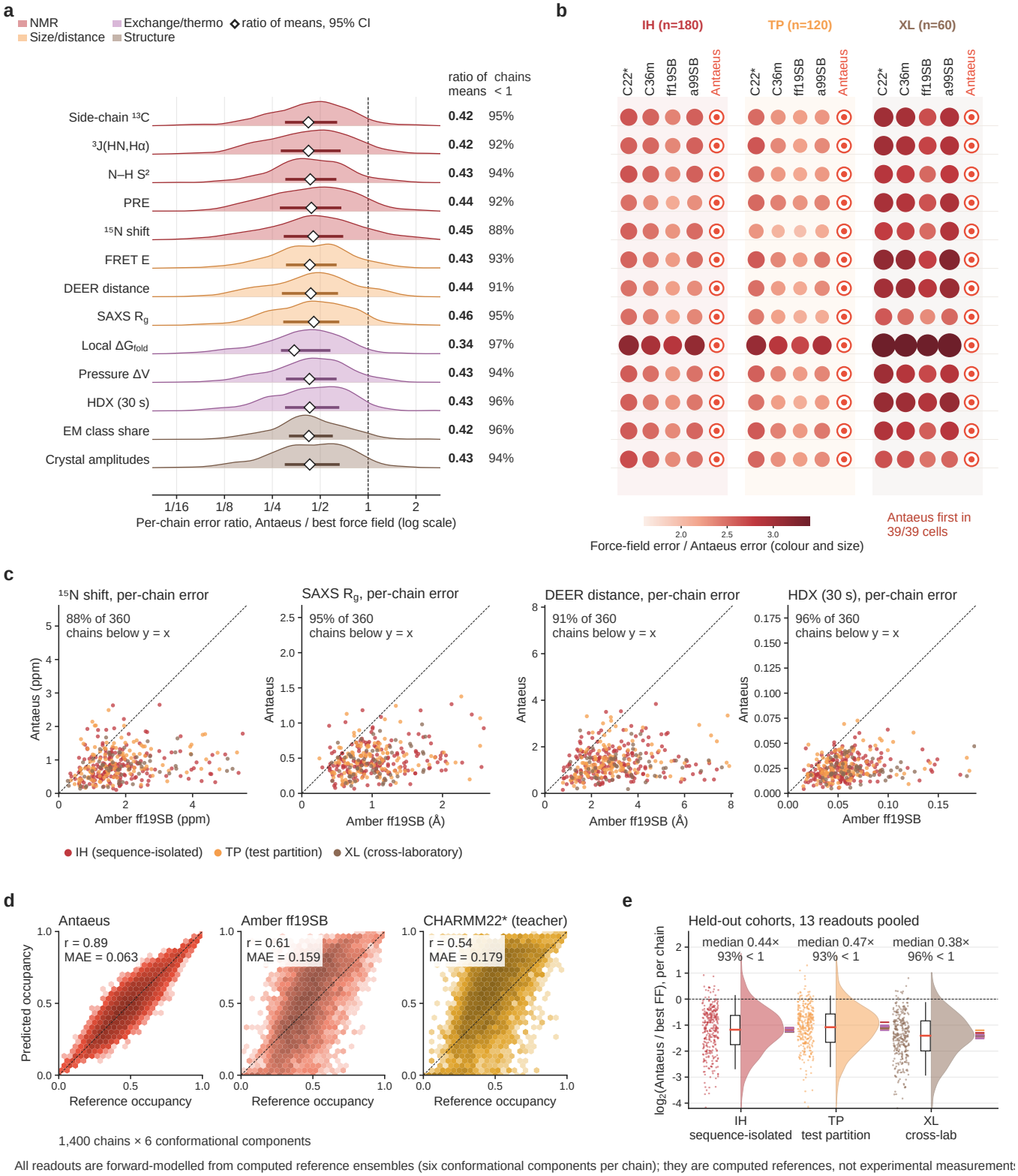
Reference-ensemble validation on 360 proteins and 13 readouts. **a**, Per-protein error ratio of Antaeus to the best force field (log scale) for 13 readouts forward-modelled from computed reference ensembles: ridges, distributions over proteins; diamonds and bars, ratio of mean errors with 95% interval from protein bootstrap; right, ratio of means and percentage of proteins with ratio below 1. **b**, Error of each force field relative to Antaeus for every readout and cohort (IH, *n* = 180; TP, *n* = 120; XL, *n* = 60); colour and size, ratio; Antaeus, open circle (ratio 1). **c**, Per-protein errors of Antaeus against Amber ff19SB for four readouts, coloured by cohort, with the percentage of proteins below the diagonal. **d**, Predicted against reference occupancies of six conformational components for 1,400 ATLAS proteins, for Antaeus, Amber ff19SB and the teacher CHARMM22*. **e**, Per-protein log_2_ error ratio of Antaeus to the best force field, all 13 readouts pooled, by cohort: half-violins, distributions; boxes, interquartile ranges with medians; points, a random subset of proteins; ticks at right, medians of individual readouts. All readouts are computed from reference ensembles; they are not experimental measurements.

**Extended Data Fig. 6.**
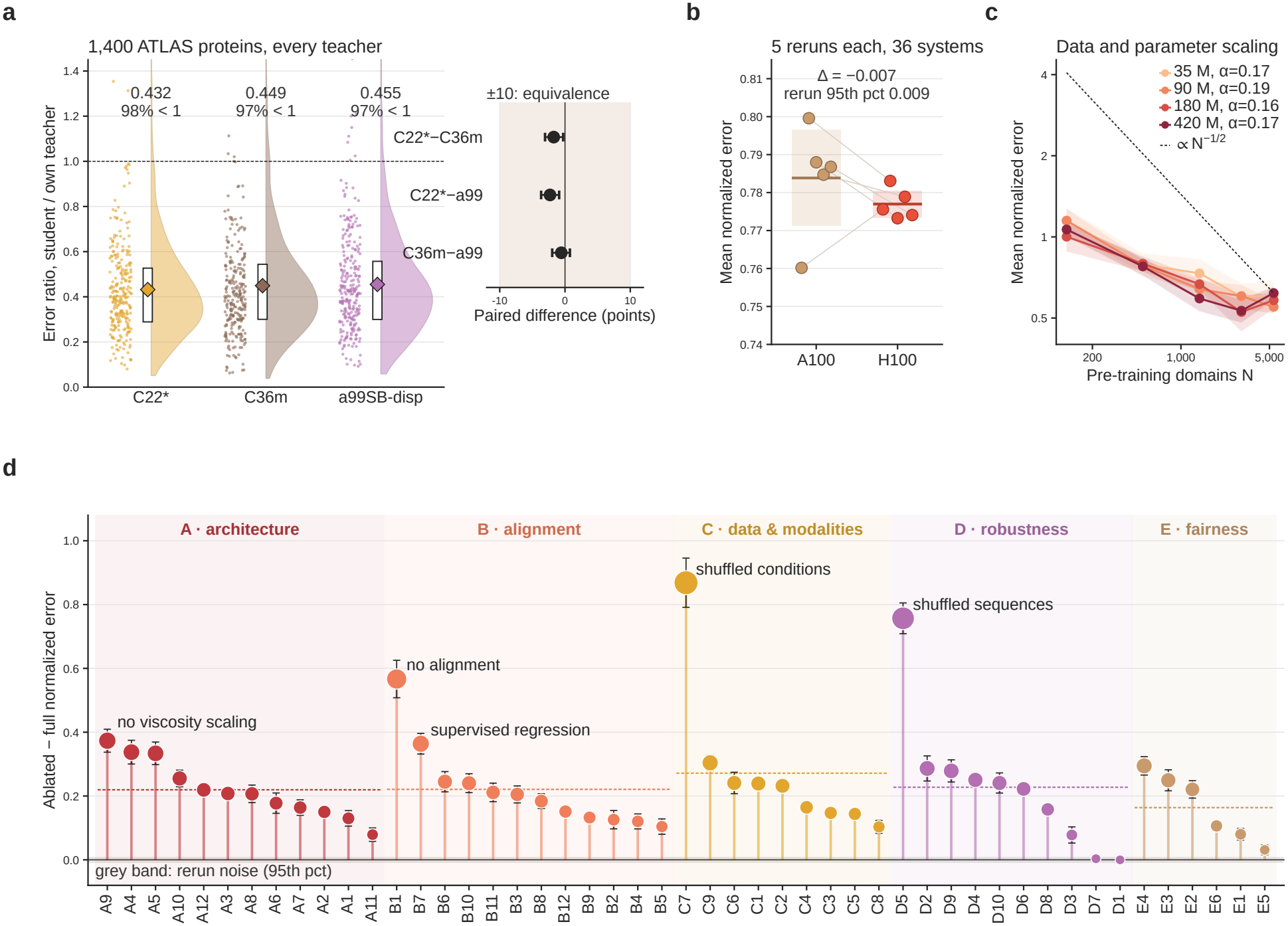
Teacher swap, hardware reruns, scaling and ablations. **a**, Error ratio of the student to its own teacher for three teachers trained on the same 1,400 ATLAS proteins (chemical shifts and SAXS, geometric mean): half-violins and points, proteins; boxes, interquartile ranges; diamonds, means with 95% intervals; numbers, mean ratio and percentage of proteins below 1. Right, paired differences between teachers (percentage points; mean and 95% interval) with a± 10-point equivalence band. **b**, Mean normalized error of five complete reruns on A100 and H100 hardware (36 systems); lines pair reruns; boxes, mean and 95% interval. **c**, Mean normalized error against the number of pretraining domains for four model sizes (mean± s.d.), with the fitted scaling exponent *α*; dashed line, *N* ^−1/2^ reference. **d**, Change in normalized error (ablated minus full model) for ablations in five groups, sorted within groups (36 systems; mean and 95% interval; marker size proportional to effect); dashed lines, group means; grey band, 95^th^ percentile of the difference between reruns. Definitions and per-configuration results are in Supplementary Figs 18 and 19 and Supplementary Table 5.

**Extended Data Fig. 7.**
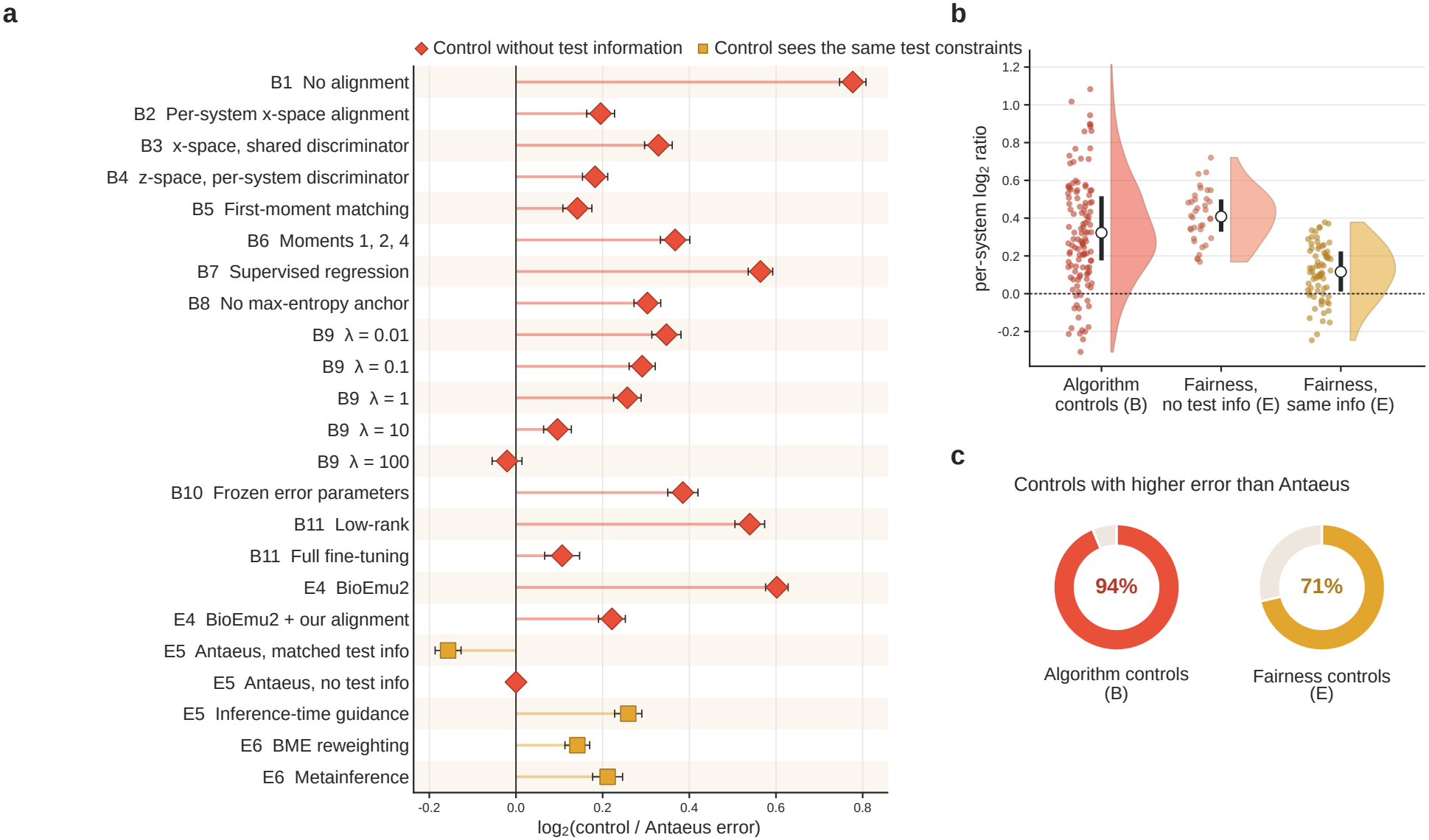
Alignment algorithm and fairness controls. **a**, log_2_ ratio of control error to Antaeus error for alignment variants (B1–B11) and fairness controls (E4–E6). Red diamonds, controls without test information; gold squares, controls given the same experimental constraints for each test system as an inference-time input. Points, means; bars, 95% intervals. **b**, Per-system log_2_ ratios for algorithm controls and for fairness controls without and with test information. **c**, Fraction of controls with higher error than Antaeus.

**Extended Data Fig. 8.**
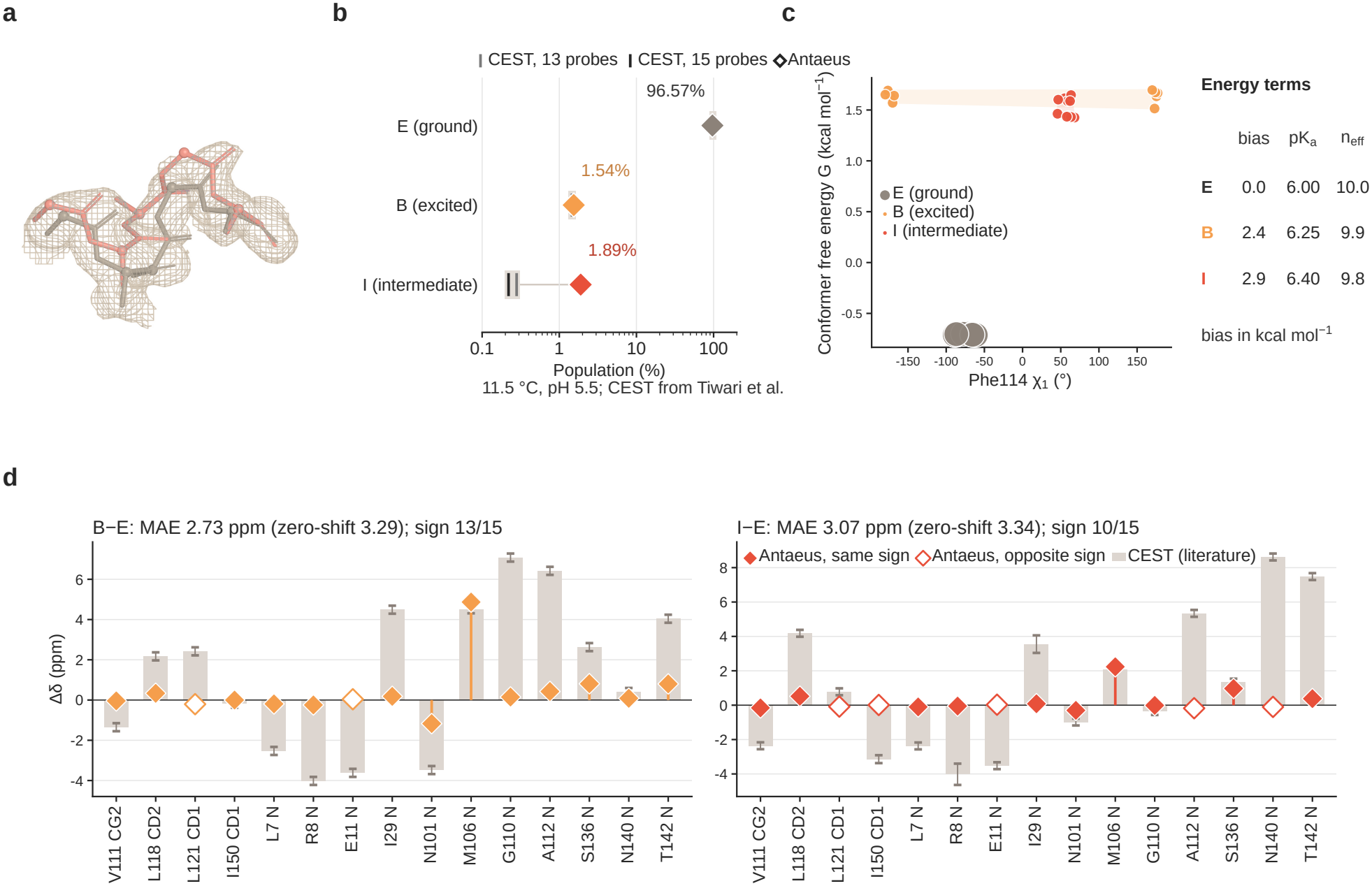
T4 lysozyme L99A: three-state prediction compared with CEST. **a**, Representative structure of the predicted intermediate I (pink) overlaid on the ground state (grey) in the cavity region, with the density of samples (mesh). **b**, Populations of the ground state E, the excited state B and the intermediate I (log scale) from Antaeus (diamonds) and from three-state CEST fits with 13 and 15 probes at 11.5 °C and pH 5.5 (ticks; ref. 44). **c**, Phe114 *χ*_1_ angle against conformer free energy for the 30 conformers that make up the three states (marker size, ensemble weight; shading, convex hull of each state); right, effective energy terms per state. **d**, Chemical-shift differences B− E (left) and I −E (right) at 15 probes from CEST (bars, with uncertainties) and Antaeus (diamonds; open, opposite sign), with mean absolute errors, the zero-shift baseline and the number of probes with the measured sign.

**Extended Data Fig. 9.**
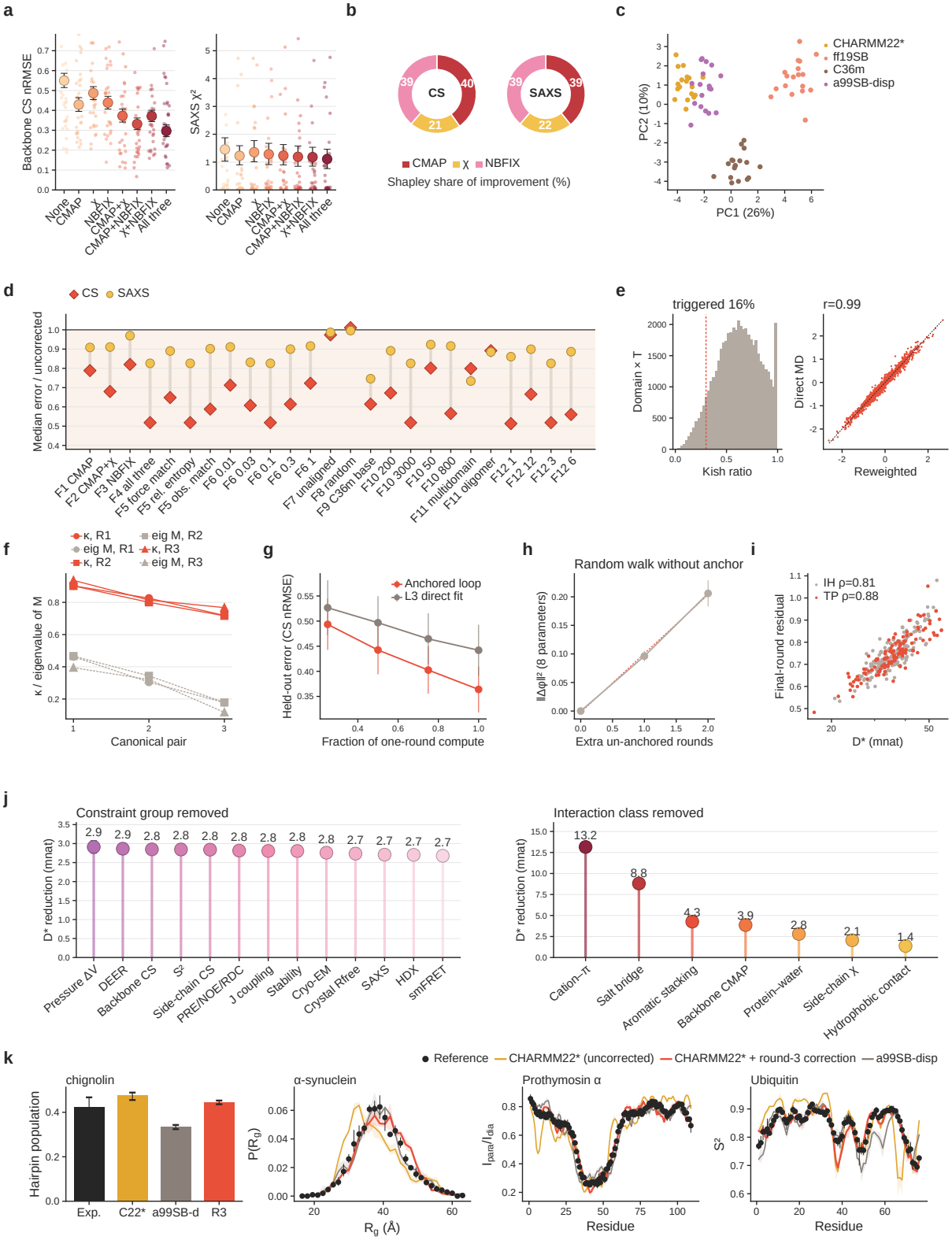
Reverse distillation, the student–teacher loop and further benchmarks. **a**, Backbone chemical-shift error and SAXS *χ*^2^ of simulations with the base force field and with each combination of CMAP, *χ* and NBFIX corrections (points, systems; circles, means with 95% intervals). **b**, Shapley shares of the improvement. **c**, Principal components of correction parameters refitted on four base force fields. **d**, Median error relative to the uncorrected force field for distillation ablations F1–F12, including distillation from the unaligned model (F7) and random corrections of the same size (F8). **e**, Kish effective-sample fraction after reweighting mdCATH frames (dashed line, resimulation threshold) and reweighted against directly simulated observables for 100 verification domains. **f**, Canonical correlations *κ* and eigenvalues of the contraction matrix *M* for rounds 1–3. **g**, Held-out error against compute for the anchored loop and direct fitting. **h**, Squared parameter displacement over rounds without the experimental anchor. **i**, Final-round residual against the functional-form gap *D*^★^ per protein. **j**, Reduction of *D*^★^ when each constraint group (left) or interaction class (right) is removed and refitted. **k**, Chignolin hairpin population, *α*-synuclein radius-of-gyration distribution, prothymosin *α* PRE profile and ubiquitin order parameters from uncorrected and round-3 CHARMM22* and a99SB-disp. Per-system results are in Supplementary Figs 16, 17, 20 and 34–37.

**Extended Data Fig. 10.**
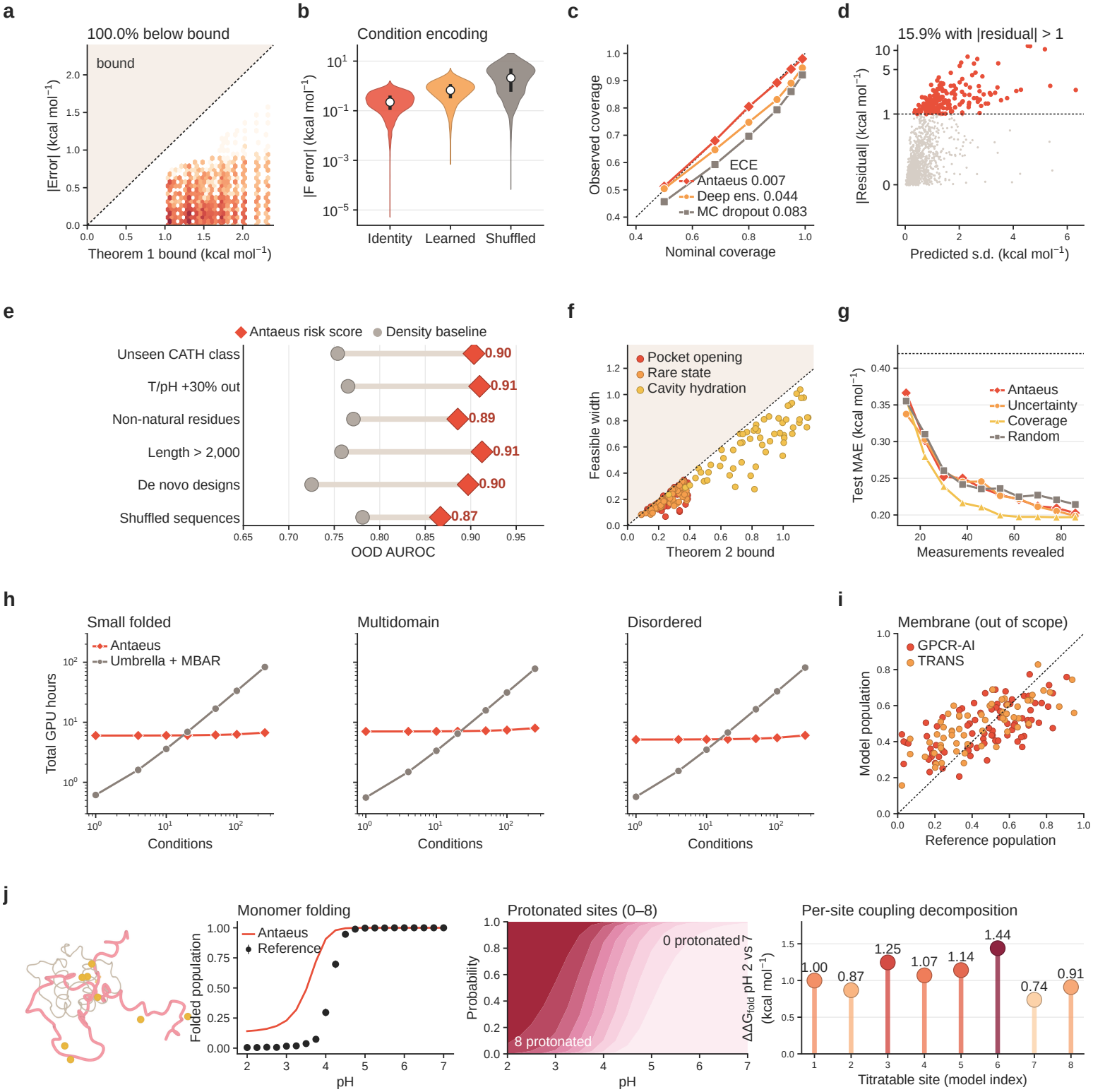
Condition extrapolation, calibration, out-of-distribution detection, active selection and HdeA acid response. **a**, Free-energy error against the Theorem 1 bound for 3,920 extrapolation test points. **b**, Free-energy error under the identity layer, a learned condition embedding and shuffled condition labels. **c**, Observed against nominal coverage of prediction intervals for Antaeus, a deep ensemble and Monte Carlo dropout, with expected calibration errors. **d**, Absolute residual against predicted standard deviation; red, residuals above 1 kcal mol^−1^. **e**, Out-of-distribution detection (AUROC) by the Antaeus risk score and a density baseline for six shift types. **f**, Feasible width of three target functionals against the Theorem 2 bound. **g**, Test error against the number of measurements revealed for four acquisition strategies; dashed line, error with no measurements. **h**, Total GPU hours against the number of conditions queried for Antaeus and umbrella sampling with MBAR, for three system types. **i**, Predicted against reference populations for membrane receptors and transporters, which are outside the training distribution. **j**, HdeA. Structure with titratable sites (yellow); folded population against pH (reference and Antaeus); probabilities of protonation microstates; per-site contributions to the folding free-energy change between pH 2 and pH 7.

